# Field-to-fuel processing of metabolically engineered oil sorghum for 2G bioethanol production and oil recovery

**DOI:** 10.64898/2026.12.16.774369

**Authors:** Narendra Naik Deshavath, Mounika Durga Nenavath, Kiyuol Park, Chunhwa Jang, Jung Woo Lee, Edgar B. Cahoon, DoKyoung Lee, Vijay Singh

**Author notes:** Corresponding author: Prof. Vijay Singh.

## Abstract

Metabolically engineered sorghum crops hyperaccumulate lipids in their vegetative tissues and are emerging as modern bioenergy crops with high energy-density potential for producing bioethanol and sustainable aviation fuel. Bioprocessing these oil sorghum crops to maximize oil recovery and bioethanol production remains challenging and underexplored. Triglycerides (TAGs) and total fatty acids (TFA) in transgenic sorghum genotypes TxHO-1, TxHO-2, and TxHO-3 from the grain (TX430) background, and RmHO-1 and RmHO-2 from the sweet (Ramada) background, harvested in Illinois and Nebraska in 2023 and 2024, were evaluated. The highest lipid-accumulating genotypes were selected for an end-to-end bioprocess pipeline for lipid recovery and bioethanol production to assess energy density. Hydrothermal pretreatment was followed by a semi-integrated bioprocess that combines enzymatic hydrolysis and fermentation to produce bioethanol from bagasse. TxHO-2 and RmHO-1 were the highest lipid-accumulating transgenic genotypes; among them, TxHO-2 accumulated TAG levels 26- to 29-fold higher than those of its parental genotype. Total fatty acids increased after hydrothermal pretreatment due to biomass volatilization and hydrolysis of ester bonds between glycerol and fatty acids in TAGs and phospholipids, as evidenced by a 1.13-fold higher recovery than from the raw biomass. With fed-batch enzymatic hydrolysis, sugar yields of 99.17 ± 2.09 g/L to 117.37 ± 6.42 g/L were attained at 30% (w/v) solids loading for all selected samples. All 2023 harvests achieved an industrial ethanol titer threshold of 40 g/L, except for TX430 wild type (37.24 g/L) and TxHO-2 (34.84 g/L) harvested in Nebraska. No ethanol production occurred in TX430 wild-type and TxHO-2 samples from the 2024 Nebraska harvest or in Illinois wild-type Ramada sorghum harvests due to higher inhibitor concentrations, whereas the remaining samples fermented to 48.78–57.41 g/L ethanol. RmHO-1 from the 2023 Illinois harvest had an energy density 11 GJ higher than its parental genotype (52.38 GJ) and the highest among all transgenic genotypes. In contrast, TxHO-2, which had higher TFA accumulation, could produce a higher SAF yield per hectare based on the 2023 harvest.

## 1. Introduction

Declining crude oil reserves and ongoing energy demand necessitate the search for alternative renewable liquid fuels to meet transportation needs.^1^ Bioethanol is one of the most prominent renewable liquid fuels for transportation.^2^ Ethanol was used as a transportation fuel during World War II because of crude oil shortages.^1^ Several countries have implemented ethanol–gasoline blending to reduce greenhouse gas emissions.^3^ An executive summary on ethanol as a marine fuel for the United States, released in 2026 by the Maritime Ethanol Movement (MEMA) in collaboration with the American Bureau of Shipping (ABS), indicates that ethanol is a cost-competitive, low-emission pathway for marine fuel.^4^ Producing ethanol from starch- and sucrose-based agricultural feedstocks is a well-established commercial process. However, using such edible portions of agricultural feedstocks for bioethanol production raises significant food security concerns. Lignocellulosic biomass is an abundant renewable resource for bioethanol production. Inedible portions of agricultural crops, such as corn, sugarcane, rice, wheat, and sorghum, serve as sources of lignocellulosic biomass.^3^ Substantial progress has been made in producing bioethanol from lignocellulosic feedstocks, including deconstructing the lignocellulosic matrix without an acid catalyst, reducing pretreatment temperatures, recovering and reusing catalysts, eliminating detoxification steps, and using cost-effective nitrogen sources to complete the fermentation of glucose and xylose.^5,6^ Incomplete hydrolysis of structural carbohydrates, high enzyme costs, and low ethanol productivity and yield are among the principal factors hindering the commercialization of lignocellulosic biorefineries.

Rather than focusing solely on second-generation (2G) ethanol production, it would be beneficial to generate commercially viable coproducts. Corn oil, corn steep liquor, and gluten proteins are major coproducts of corn-based bioethanol industries and have significant commercial value in the global market.^7,8^ Although lignin-rich residue is typically returned to fields or burned to generate low-grade heat for steam, lignin remains a major potential coproduct of lignocellulosic biomass conversion. It is the largest renewable source of aromatic compounds and can be converted into sustainable aviation fuel (SAF). Considerable progress has been made in producing SAF from lignin using hydrodeoxygenation catalysts. Estimates suggest that 15 billion gallons of jet-range hydrocarbons could be generated from 90 million dry tons of lignin.^9^

Lipid-based feedstocks are another potential source for producing SAF. Most SAF is produced by hydrodeoxygenating plant-based lipid feedstocks to create iso- and n-alkane hydrocarbons.^9^ SAF produced from lipid feedstocks must be blended with conventional Jet A fuel before use in aircraft to meet the ASTM D7566 fuel quality standard.^10^ Meeting the projected domestic SAF demand of 3 billion gallons by 2030^11^ will require metabolically engineered bioenergy crops that hyperaccumulate lipids. Recently developed bioenergy crops, such as the transgenic sugarcane line oilcane 1566, transgenic energycane L13, and oil sorghum, accumulate lipids alongside sugars.^12–14^ Oilcane 1566 and energycane L13 achieved approximately half the lipid yield of the commercial soybean crop (∼0.7 tons/ha).^12,15^ Oil sorghum varieties showed improved lipid accumulation, with the potential to exceed soybean lipid yields.^16^ While preliminary lipid data from the nodal leaves and stem internodes of oil sorghum are encouraging, its biofuel potential still needs to be evaluated through a field-to-fuel bioprocess pipeline to accurately represent lipid yields for SAF applications and second-generation bioethanol yields from newly developed oil sorghum varieties. Previous bioprocess studies on oilcane and energycane recovered 55% and 89%, respectively, of their lipid potential, yielding 0.2 MT/ha and 0.38 MT/ha, and showed delayed 2G ethanol production due to higher concentrations of intrinsic inhibitors.^6,15,17^ These findings have spurred exploration of improved bioprocessing strategies to enhance lipid recovery and ethanol production from oil sorghum.

This is the first study to investigate the bioprocessing of oil-producing sorghum genotypes from grain (TX430) and sweet (Ramada) backgrounds, evaluating lipid accumulation and changes in structural carbohydrates in sorghum lignocellulosic biomass. Additionally, the highest lipid-yielding oil sorghum genotype from each harvest year, background, and location was selected for an end-to-end bioprocessing pipeline for 2G ethanol production and lipid recovery, employing a hydrothermal pretreatment-based biorefinery approach. Finally, bioethanol and oil yields per hectare were estimated to determine the energy density of oil sorghum genotypes relative to their parental genotypes and to assess their potential for sustainable aviation fuel production.

## 2. Materials and methods

### 2.1. Sorghum cultivation and feedstock collection

Transgenic sorghum variants from the TX430 (grain) and Ramada (sweet) backgrounds were used as feedstocks.^14,16^ The TX430 background comprised four genotypes, one wild type (TX430) and three transgenic variants (TxHO-1, TxHO-2, and TxHO-3), and the Ramada background comprised three genotypes, two transgenic (RmHO-1 and RmHO-2) and one wild type (Ramada). A total of seven genotypes were cultivated in Nebraska and Illinois over two consecutive years, 2023 and 2024, with six replicate plots per genotype, except for TxHO-1, which had four. From the 2023 harvest, 5 kg of fresh biomass was collected from each plot (82 samples total) and used for bioprocessing to extract juice and produce bagasse. In total, 11 genotype–location combinations were harvested, from Illinois (seven genotypes; TX430 and Ramada backgrounds) and Nebraska (four genotypes; TX430 background only), instead of 14, because a severe storm in Nebraska damaged the Ramada-background plants. For the 2024 harvest, a composite 5 kg sample of fresh biomass was collected for each genotype from its six plots.

### 2.2. Lab-scale bioprocessing of sorghum feedstock

Whole sorghum plants were processed through a conventional juicer (Edwards Engineering Crop, SCM-APL-3C, IL) to extract juice, which was passed through a 100 *μm* screen to remove suspended particles. The resulting wet bagasse was washed on a Vibro-Energy Separator (SWECO, HX48S686CBTL, Florence, KY) to remove residual sugars, then dried at 48 °C in a tray dryer until the moisture content fell below 5% (w/w). To reduce particle size, bagasse was hammer-milled (Schutte-Buffalo Industrial Hammer Mill, W-8-H, Buffalo, NY) using a 0.5 mm screen. Juice and bagasse were stored at −10 °C until use. Soxhlet extraction of raw bagasse samples was performed using modified National Renewable Energy Laboratory (NREL) procedures, with sequential hexane, water, and ethanol extraction, to prepare extractive-free biomass for structural carbohydrate and lignin analysis.^18,19^ Lipid extraction from raw bagasse samples was performed using previously described methods with slight modifications,^20,21^ with 1 mg of triheptadecanoin added as an internal standard. A detailed procedure is outlined in Section 2.5.

The highest lipid-accumulating transgenic genotype from each of the TX430 and Ramada backgrounds was selected for each location (Illinois and Nebraska) and harvest year to investigate bioethanol production and lipid recovery potential. The results were compared with those of the corresponding wild-type (parental) genotypes.

### 2.3. Hydrothermal pretreatment for deconstruction of lignocellulosic matrix

Hydrothermal pretreatment of sorghum bagasse samples was conducted in a fluidized sand bath (IFB-51 Industrial Fluidized Bath, Techne Inc., Burlington, NJ) using 70 mL stainless-steel screw-cap tubular reactors with a 50 mL working volume. Sorghum bagasse was loaded into the reactor at a 20% (w/v) solids loading, and hydrothermal pretreatment was performed by immersing the reactor in a sand bath at 180 °C for 10 min, followed by quenching in a 20 °C water bath.^22^ Pretreatment temperature was monitored using an integrated thermocouple in the reactor. The pretreated bagasse was transferred to weighing boats and dried overnight at 45 °C, without washing or separating the pretreatment liquor from the solids. Compositional analysis of hydrothermally pretreated bagasse was performed according to the modified NREL procedures.^23^

### 2.4. Semi-integrated bioprocess

A semi-integrated bioprocess (integrating enzymatic hydrolysis and fermentation in the same vessel) was performed in a 250 mL screw-cap conical flask containing 12 g of dry solids in 40 mL of liquid, corresponding to a 30% (w/v) solids loading.^6^ Solids were added in fed-batch mode, with 4 g of dry solids added at 0, 4, and 10 h, to reach 30% (w/v) solids loading for 2023 harvest samples. For the 2024 harvest, hydrothermally pretreated samples were loaded directly into the flask without drying to initiate enzymatic hydrolysis at 20% (w/v) solids loading, followed by the addition of partially dried solids (≤10% w/w moisture) to reach 30% (w/v) solids loading. A single dose of an enzyme cocktail, consisting of cellulase (40 mg protein/g cellulose) and hemicellulase (14.5 mg protein/g xylan), was added at 0 h.^24^ Enzymatic hydrolysis was performed in a shaking incubator at 50 °C and 186 rpm for 18 h (2023 harvest samples) or 10 h (2024 harvest samples). A 0.6 mL aliquot of the enzymatic slurry was withdrawn before each addition of solids to quantify sugars, furans, and organic acids. After hydrolysis, the slurry was cooled to room temperature, and 200 mg of urea (equivalent to 4 g/L) was dissolved in the enzymatic slurry. The slurry pH was then adjusted to 5.6-5.8 with 5 N NaOH. Fermentation was initiated by inoculating 1 mL of the engineered xylose-fermenting *Saccharomyces cerevisiae* seed culture, followed by incubation at 30 °C and 186 rpm for 144 h.^6^ A 0.6 mL aliquot of the slurry was collected at 24 h intervals to quantify sugars and ethanol. Phenolic compounds in the fermentation broth were analyzed by gas chromatography-mass spectrometry (GC/MS). ^6^

### 2.5 Lipid extraction and quantification of TAG and TFA

One gram of raw or pretreated bagasse was weighed into a 50 mL screw-cap centrifuge tube, then 0.1 mL of triheptadecanoin (as an internal standard from a 10 mg/mL stock dissolved in toluene), 10 mL of isopropanol, and 15 mL of hexane were added. The mixture was homogenized twice at 5000 rpm for 1 min each, with a 30 s interval between homogenizations. The slurry was rotated in a wrist-action shaker at ambient temperature for 10 min. Next, 16 mL of sodium sulfate solution (6.7% w/v) was added, and the mixture was rotated for an additional 10 min in the wrist-action shaker. The mixture was centrifuged at 200 rpm for 20 min, and the top non-polar organic phase was transferred into a pre-weighed screw-cap tube and placed in an oven at 45 °C overnight to evaporate hexane. The extracted lipid samples were stored at −10 °C until TAG and TFA were quantified by GC/FID.^25^

### 2.6. High-performance liquid chromatography (HPLC)

Sugars, furans, organic acids, and ethanol were quantified using a Waters HPLC system (Waters e2695 Separation Module, Waters Corporation, Milford, MA, USA) equipped with a 214 refractive index (RI) detector and an Aminex HPX-87H column (300 × 7.8 mm, 9 µm particle size, Bio-Rad Laboratories, Hercules, CA, USA) maintained at 30 °C and 65 °C, respectively. A 5 mM H2SO4 was used as the eluent at a flow rate of 0.6 mL/min.

### 2.7. Statistical analysis

Structural carbohydrate, lignin, and lipid analyses were conducted in triplicate for all samples. Enzymatic hydrolysis and fermentation were conducted in duplicate. Results are reported as means ± standard deviations. ANOVA followed by Tukey’s post hoc test was used to compare lipid, cellulose, xylan, and lignin contents across all genotypes, harvest years, and locations, with differences in means considered significant at α = 0.05. The same test was applied to the sugar yields from enzymatic hydrolysis of selected bioprocessing samples. Tukey’s test was chosen because it is well suited to pairwise comparisons of group means across all genotypes, harvest years, and locations. Statistical analysis was performed using OriginPro (Version 2026b, OriginLab Corporation, Northampton, MA, USA).

## 3. Results and Discussion

### 3.1. Composition of sorghum biomass

#### 3.1.1. Structural carbohydrates and lignin

Structural carbohydrate and lignin contents of sorghum biomass samples are shown in Tables 1a-1g. Plot-wise compositional data for the 2023 sorghum biomass samples are shown in the supplementary information (Tables S1a-S1n). Performing hexane extraction before water and ethanol extraction in the compositional analysis enables gravimetric estimation of lipid accumulation. The increase in hexane-extractable content in all transgenic sorghum biomass samples relative to their parental genotypes is an excellent proxy for lipid accumulation (Tables 1a-1g). Hexane is widely used in the oilseed industry for lipid extraction and the production of defatted protein. Hexane dissolves hydrophobic lipids efficiently due to its nonpolar nature. Compared with wild-type bagasse from the grain background, wild-type bagasse from the sweet background had slightly higher cellulose and hemicellulose contents. This was observed in both harvest years (2023 and 2024). Morphologically, sweet sorghum stems are taller and firmer than those of grain sorghum, which can be attributed to cellulose, which provides support, strength, and structural rigidity to taller stems. Sweet sorghum genotypes harvested in 2024 had the highest cellulose content among all sorghum samples (Table 1f). Biomass composition varied when the same genotype was cultivated at two locations across different harvest years (Fig. S1a to S1c). However, the Tukey post hoc test confirmed that the agronomic conditions in 2023 and 2024 did not significantly affect the cellulose, xylan, and lignin contents of wild-type sweet sorghum from Illinois or TxHO-3 from Nebraska (Tables 1b and 1f; Fig. S1a to S1c). Likewise, the cellulose and xylan contents of TX430 from the 2023 and 2024 Illinois harvests did not differ significantly (Fig. S1a and S1b).

**Table 1a.** Compositional analysis of bagasse samples from TX430 background 2023 Illinois harvest.

| **Composition (%)** | **Wild type** | **TxHO-2** | **TxHO-1** | **TXHO-3** |
|---|---|---|---|---|
| Extractive | 15.14±0.34 | 18.94±0.83 | 19.35±0.88 | 16.73±0.82 |
| *Hexane* | *3.42±0.65* | *6.18±0.49* | *4.67±1.16* | *4.15±0.32* |
| *Water* | *8.96±0.82* | *9.66±1.07* | *10.37±0.71* | *8.56±0.81* |
| *Ethanol* | *2.73±0.41* | *3.08±0.49* | *3.49±0.48* | *4.01±0.88* |
| Cellulose | 38.14±1.54 | 32.91±0.25 | 36.13±1.92 | 33.75±1.19 |
| Hemicellulose | 21.05±0.66 | 20.46±0.96 | 19.05±1.02 | 21.48±0.81 |
| *Xylan* | *15.08±0.52* | *15.89±0.55* | *15.31±0.85* | *16.02±0.62* |
| *Arabinose* | *2.43±0.11* | *1.87±0.91* | *0.32±0.03* | *2.07±0.18* |
| *Acetic acid* | *3.53±0.24* | *3.21±0.88* | *3.41±0.18* | *3.38±0.12* |
| Acid-insoluble lignin | 15.46±0.59 | 12.57±0.67 | 15.28±1.05 | 16.27±0.34 |

**Table 1b.**
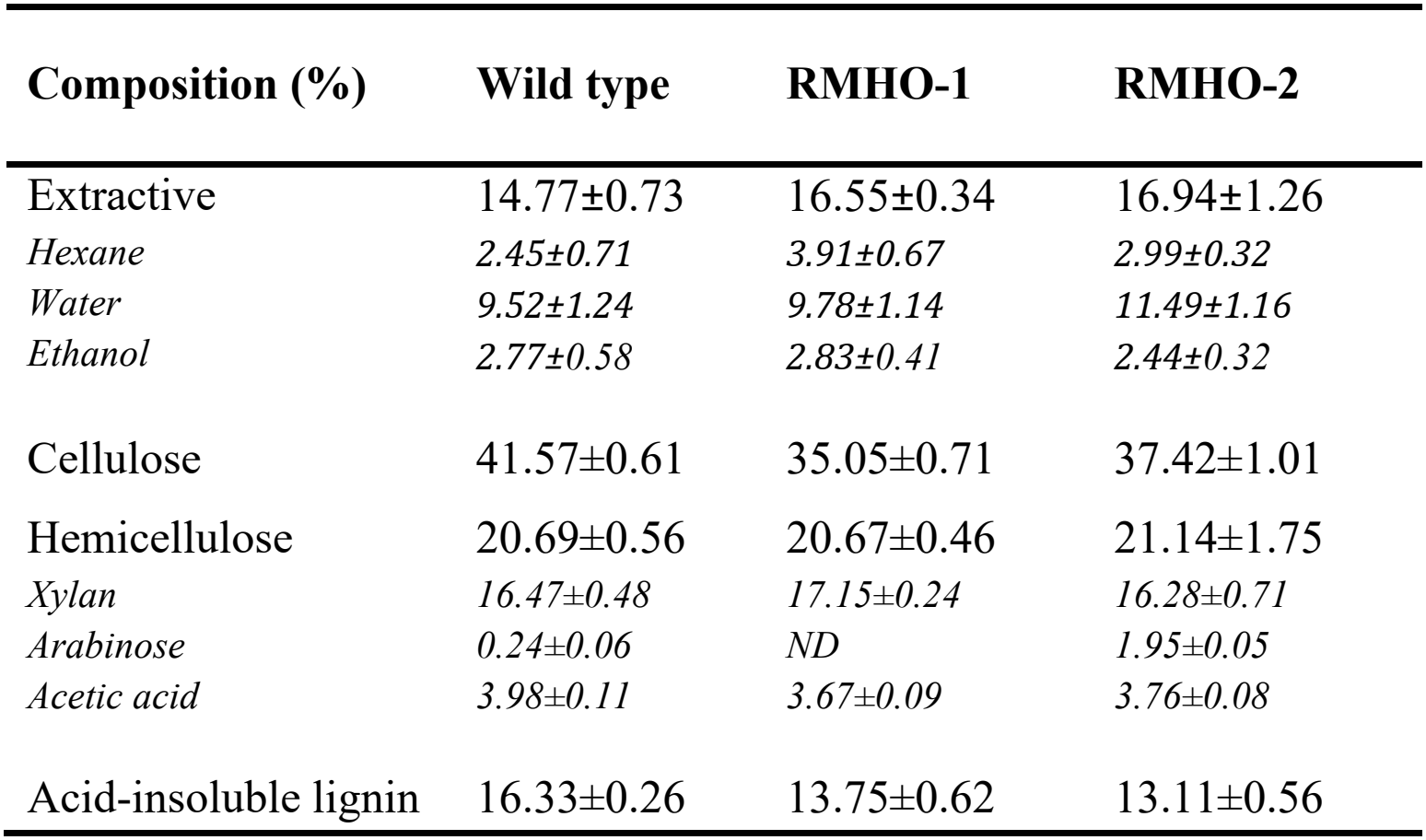
Compositional analysis of bagasse samples from Ramada background 2023 Illinois harvest.

**Table 1c.** Compositional analysis of bagasse samples from TX430 background 2023 Nebraska harvest.

| **Composition (%)** | **Wild type** | **TxHO-2** | **TxHO-1** | **TXHO-3** |
|---|---|---|---|---|
| Extractive | 15.89±1.75 | 19.41±1.85 | 18.47±0.55 | 16.78±0.39 |
| *Hexane* | *2.76±0.53* | *6.28±0.51* | *5.66±1.42* | *4.51±0.44* |
| *Water* | *9.52±2.04* | *9.27±1.18* | *8.38±0.35* | *8.73±0.84* |
| *Ethanol* | *3.59±0.54* | *3.83±0.34* | *3.57±0.37* | *3.53±0.76* |
| Cellulose | 31.53±0.70 | 32.86±1.15 | 28.94±0.75 | 30.89±0.25 |
| Hemicellulose | 21.57±0.54 | 19.91±0.45 | 21.55±0.33 | 22.46±1.24 |
| *Xylan* | *17.97±0.86* | *16.11±0.34* | *15.92±0.23* | *17.21±0.14* |
| *Arabinose* | *ND* | *0.27±0.05* | *2.49±0.04* | *2.31±0.41* |
| *Acetic acid* | *4.51±1.05* | *3.55±0.16* | *3.13±0.09* | *3.54±0.04* |
| Acid-insoluble lignin | 16.28±2.15 | 14.78±2.57 | 14.81±0.69 | 17.51±0.61 |

**Table 1d.** Compositional analysis of bagasse samples from Ramada background 2023 Nebraska harvest.

| **Composition (%)** | **Wild type** | **RMHO-1** | **RMHO-2** |
|---|---|---|---|
| Extractive | 16.08±2.26 | 17.15±1.26 | 15.37±2.41 |
| *Hexane* | *1.26±0.47* | *2.35±0.37* | *2.71±0.43* |
| *Water* | *12.73±2.53* | *12.15±1.58* | *10.64±2.31* |
| *Ethanol* | *2.14±0.19* | *2.63±0.68* | *2.01±0.21* |
| Cellulose | 35.98±1.78 | 34.77±1.89 | 36.82±1.87 |
| Hemicellulose | 22.58±2.03 | 22.13±0.91 | 22.85±0.59 |
| *Xylan* | *17.46±1.27* | *17.85±0.91* | *18.19±1.01* |
| *Arabinose* | *ND* | *ND* | *1.61±0.46* |
| *Acetic acid* | *3.93±0.13* | *4.09±0.21* | *4.02±0.26* |
| Acid-insoluble lignin | 15.36±2.72 | 15.81±2.15 | 14.21±0.71 |

**Table 1e.** Compositional analysis of bagasse samples from TX430 background 2024 Illinois harvest.

| **Composition (%)** | **Wild type** | **TxHO-2** | **TxHO-1** | **TXHO-3** |
|---|---|---|---|---|
| Extractive | 17.83 | 17.68 | 13.87 | 14.91 |
| *Hexane* | *3.15* | *4.02* | *2.71* | *3.75* |
| *Water* | *6.85* | *2.93* | *7.86* | *6.83* |
| *Ethanol* | *7.81* | *10.72* | *3.29* | *4.32* |
| Cellulose | 39.01±0.56 | 37.01±0.50 | 39.21±0.31 | 35.90±1.66 |
| Hemicellulose | 20.26±1.12 | 21.37±0.84 | 24.24±1.22 | 24.65±0.72 |
| *Xylan* | *14.99±0.91* | *15.94±0.79* | *17.97±1.02* | *18.47±0.69* |
| *Arabinose* | *1.89±0.18* | *1.96±0.07* | *2.27±0.12* | *2.18±0.02* |
| *Acetic acid* | *3.38±0.12* | *3.46±0.02* | *4.00±0.14* | *3.98±0.11* |
| Acid-insoluble lignin | 11.84±0.52 | 13.41±0.48 | 19.49±0.38 | 19.84±0.68 |

**Table 1f.** Compositional analysis of bagasse samples from Ramada background 2024 Illinois harvest.

| **Composition (%)** | **Wild type** | **RMHO-1** | **RMHO-2** |
|---|---|---|---|
| Extractive | 14.97 | 15.01 | 12.98 |
| *Hexane* | *1.62* | *2.34* | *2.04* |
| *Water* | *10.41* | *9.19* | *8.36* |
| *Ethanol* | *2.93* | *3.47* | *2.57* |
| Cellulose | 41.27±1.55 | 41.92±1.38 | 42.08±0.84 |
| Hemicellulose | 22.47±1.22 | 24.56±2.03 | 24.06±0.07 |
| *Xylan* | *16.43±1.03* | *18.30±1.92* | *18.29±1.10* |
| *Arabinose* | *1.98±0.08* | *2.01±0.09* | *1.42±1.02* |
| *Acetic acid* | *4.04±0.12* | *4.25±0.01* | *4.34±0.02* |
| Acid-insoluble lignin | 16.15±0.55 | 16.73±0.53 | 17.55±0.30 |

**Table 1g.** Compositional analysis of bagasse samples from TX430 background 2024 Nebraska harvest.

| **Composition (%)** | **Wild type** | **TxHO-2** | **TxHO-1** | **TXHO-3** |
|---|---|---|---|---|
| Extractive | 15.00 | 17.40 | 15.83 | 18.43 |
| *Hexane* | *2.31* | *4.95* | *2.87* | *3.50* |
| *Water* | *9.08* | *3.04* | *10.06* | *9.42* |
| *Ethanol* | *3.59* | *9.39* | *2.89* | *5.50* |
| Cellulose | 34.46±0.27 | 32.81±0.82 | 34.72±0.50 | 30.34±0.56 |
| Hemicellulose | 27.27±0.90 | 25.93±1.04 | 26.52±1.20 | 24.21±1.41 |
| *Xylan* | *19.95±0.96* | *19.37±0.87* | *19.44±1.07* | *17.69±1.09* |
| *Arabinose* | *2.89±0.23* | *2.77±0.16* | *2.79±0.01* | *2.53±0.21* |
| *Acetic acid* | *4.42±0.16* | *3.78±0.05* | *4.27±0.14* | *3.98±0.13* |
| Acid-insoluble lignin | 18.78±0.55 | 19.41±0.38 | 18.92±0.50 | 19.95±0.14 |

#### 3.1.2. Lipids

TxHO-2 showed the highest lipid accumulation among all genotypes, regardless of sorghum background (Fig. 1a-1g). The grain-background transgenic variant TxHO-2 from the 2023 Nebraska harvest showed 29-fold higher TAG accumulation than its parental genotype (Fig. 1b). In the sweet sorghum background from the 2023 Illinois harvest, the transgenic variant RmHO-1 showed the highest lipid accumulation, 3.47±0.56% (w/w) (Fig. 1c). Regardless of cultivation location (Nebraska or Illinois) or harvest year (2023 or 2024), TxHO-2 and RmHO-1 were the highest lipid-accumulating transgenic genotypes in the grain and sweet sorghum backgrounds, respectively (Fig. 1a to Fig. 1g). The TxHO-2 genotype from the Nebraska 2023 harvest accumulated relatively more TAG (2.04±0.09% w/w) and TFA (7.21±1.04% w/w) than that from the Illinois harvest (1.72±0.16% TAG and 6.03±0.47% TFA). TxHO-1, but not TxHO-3, showed a similar trend (Fig. 1a and Fig. 1b). In contrast, all sweet-background genotypes harvested in Illinois in 2023 showed higher TAG and TFA accumulation than those harvested in Nebraska. For example, Illinois RmHO-1 had 1.5-fold higher TAG and TFA accumulation than the corresponding Nebraska sample (Fig. 1c and Fig. 1d). The TFA difference between TxHO-1 and TxHO-2, harvested from Illinois or Nebraska in 2023, was not significant (Fig. 1a and Fig. 1b). TFA content of TxHO-3 from the 2023 Illinois and Nebraska harvests did not differ significantly.

**Fig. 1.**
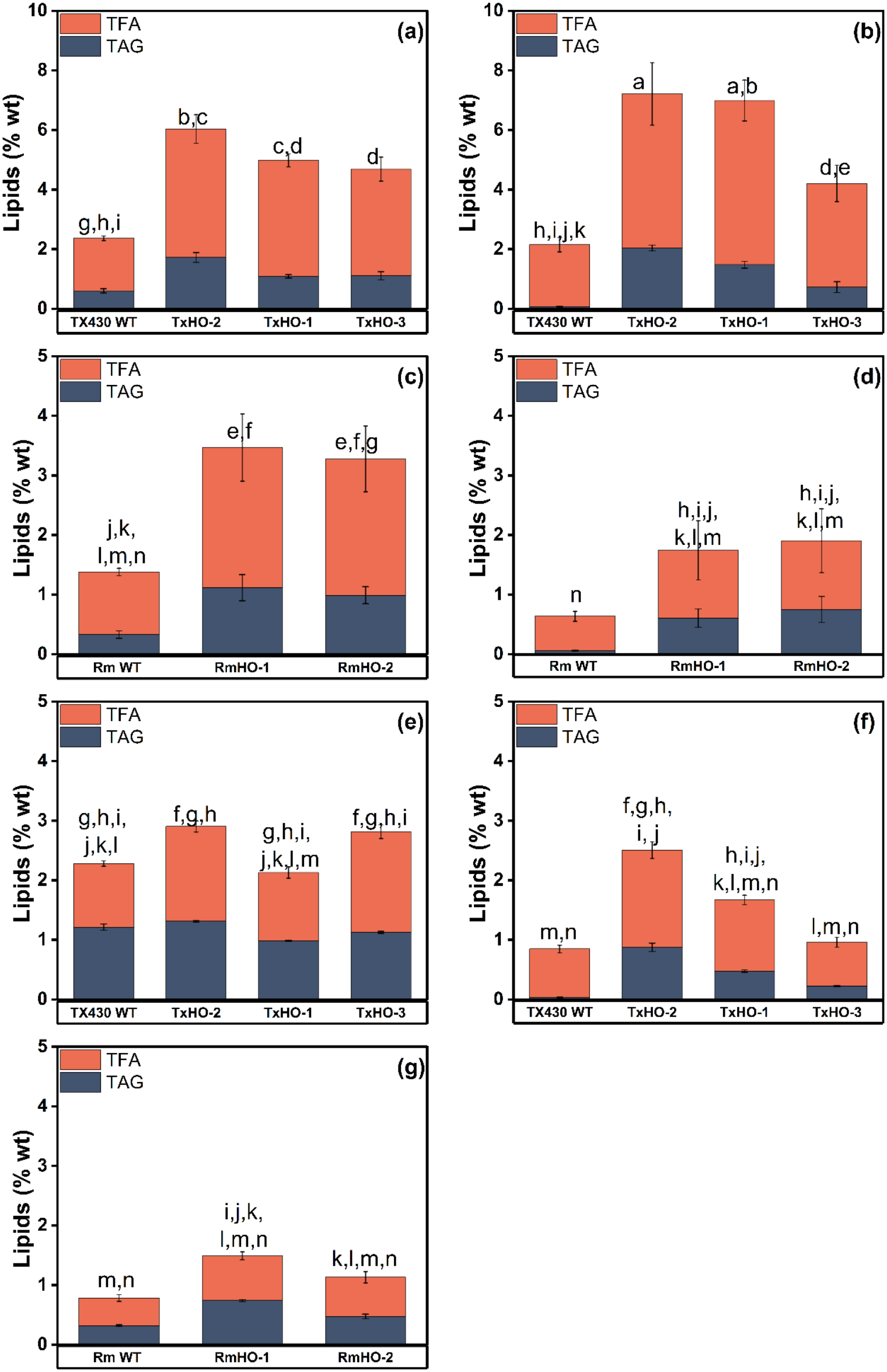
TAG and total fatty acid accumulation in wild-type and transgenic genotypes from TX430 Ramada backgrounds from Illinois and Nebraska, harvested in 2023 and 2024. TX430 genotypes harvested in 2023 from a) Illinois and b) Nebraska; Ramada genotypes harvested in 2023 from c) Illinois and d) Nebraska; TX430 genotypes harvested in 2024 from e) Illinois and f) Nebraska; Ramada genotypes harvested in 2023 from g) Illinois. Bars that do not share a letter are significantly different.

Lipid accumulation was lower in all genotypes in the 2024 harvest than in the 2023 harvest. For example, the TFA and TAG contents of Illinois TxHO-2 decreased from 6.03±0.47% and 1.72±0.16% (w/w) in 2023 to 2.90±0.09% and 1.31±0.01% (w/w) in 2024, respectively (Fig. 1a and Fig. 1e). In contrast to the 2023 harvest, grain sorghum genotypes harvested in Illinois in 2024 accumulated more lipids than those harvested in Nebraska; for example, TAG contents were 1.31±0.01% (w/w) in Illinois TxHO-2 and 0.87±0.07% (w/w) in Nebraska TxHO-2 (Fig. 1e and Fig. 1f).

The high-lipid-accumulating transgenic sorghum genotypes TxHO-2 (grain) and RmHO-1 (sweet) from two harvest years (2023 and 2024) in Nebraska and Illinois were selected for bioprocessing to investigate bioethanol production and lipid recovery. For the 2023 harvest, the highest lipid-accumulating of the six plots were selected: plots 605 and 14 for TxHO-2 and plots 106 and 13 for RmHO-1, from Illinois and Nebraska, respectively (Tables S2 and S3). To compare bioprocess efficiency between each transgenic genotype and its parental genotype, wild-type samples from plots 21 and 104 (grain) and plots 108 and 11 (sweet) were selected from Illinois and Nebraska, respectively (Tables S2 and S3).

### 3.2. Impact of hydrothermal pretreatment on structural carbohydrates and total fatty acids

Hydrothermal pretreatment of sorghum biomass enriched cellulose, xylan, and lignin (Tables 2a-2d). Evaporation of volatile compounds during hydrothermal pretreatment and drying caused mass loss, enriching the pretreated biomass in cellulose, xylan, and lignin. Previous studies have reported increases in structural carbohydrates (cellulose and xylan) and decreases in lignin content after hydrothermal pretreatment and subsequent drying of sugarcane bagasse.^6^ Unlike sugarcane, sorghum biomass undergoes greater mass loss because the stems were processed together with the leaves, which are distributed along the entire stem and cannot feasibly be removed in large-scale processing. In contrast, sugarcane leaves, which are concentrated at the top of the stem (the apex), can easily be separated from the stems during harvest. Leaves contain more extractives than bagasse because of intrinsic foliar volatile compounds that tend to evaporate during hydrothermal pretreatment and subsequent drying of sorghum biomass.

Hydrothermal pretreatment not only deconstructs plant cell walls but also denatures plant cellular organelles, thereby protecting lipids from degradation. An active plant cell produces lipases to metabolize its storage lipids, primarily TAG, for energy under stress conditions.^26^ Reductions in TAG and TFA were observed after hydrothermal pretreatment (Fig. 2a-2n), likely due to TAG hydrolysis into glycerol and free fatty acids. Some of the fatty acids released from TAG hydrolysis likely bind with salts and amino acids in lignocellulosic biomass to form fatty acid salts and amines, which are preferentially soluble in the aqueous phase during lipid extraction.^21,25^ This reduces the measured lipid content, as the method targets lipids in the organic phase. TAGs are stored in oil bodies called oleosomes, which are protected by oleosin, a structural protein that prevents TAG coalescence.^27^ Oleosins are embedded in a phospholipid monolayer that surrounds and stabilizes the oil bodies.^27^ Therefore, TAG-derived fatty acids are more likely to bind with amino acids from oleosin breakdown, forming water-soluble fatty acid derivatives. Additionally, some free fatty acids can dissolve in the aqueous phase during salting out with sodium sulfate, thereby reducing the total fatty acid content.^21^ The lipid quantification method used here employs hexane, isopropanol, and aqueous sodium sulfate: polar isopropanol effectively dissolves membrane-bound phospholipids from plant cells, whereas nonpolar hexane is highly selective for extracting TAGs and free fatty acids. Consequently, in this method, both polar and non-polar lipids dissolve in a mixture of isopropanol and hexane. After adding aqueous sodium sulfate, the hexane (organic phase) separates, while isopropanol becomes miscible with the aqueous sodium sulfate. Sodium sulfate increases the ionic strength of the aqueous phase, driving phase separation (a process called salting out). Therefore, the hexane/isopropanol method is suitable for quantifying hyperaccumulated TAGs and free fatty acids in raw (untreated) transgenic bioenergy crop biomass, but not in pretreated biomass.

**Fig. 2.**
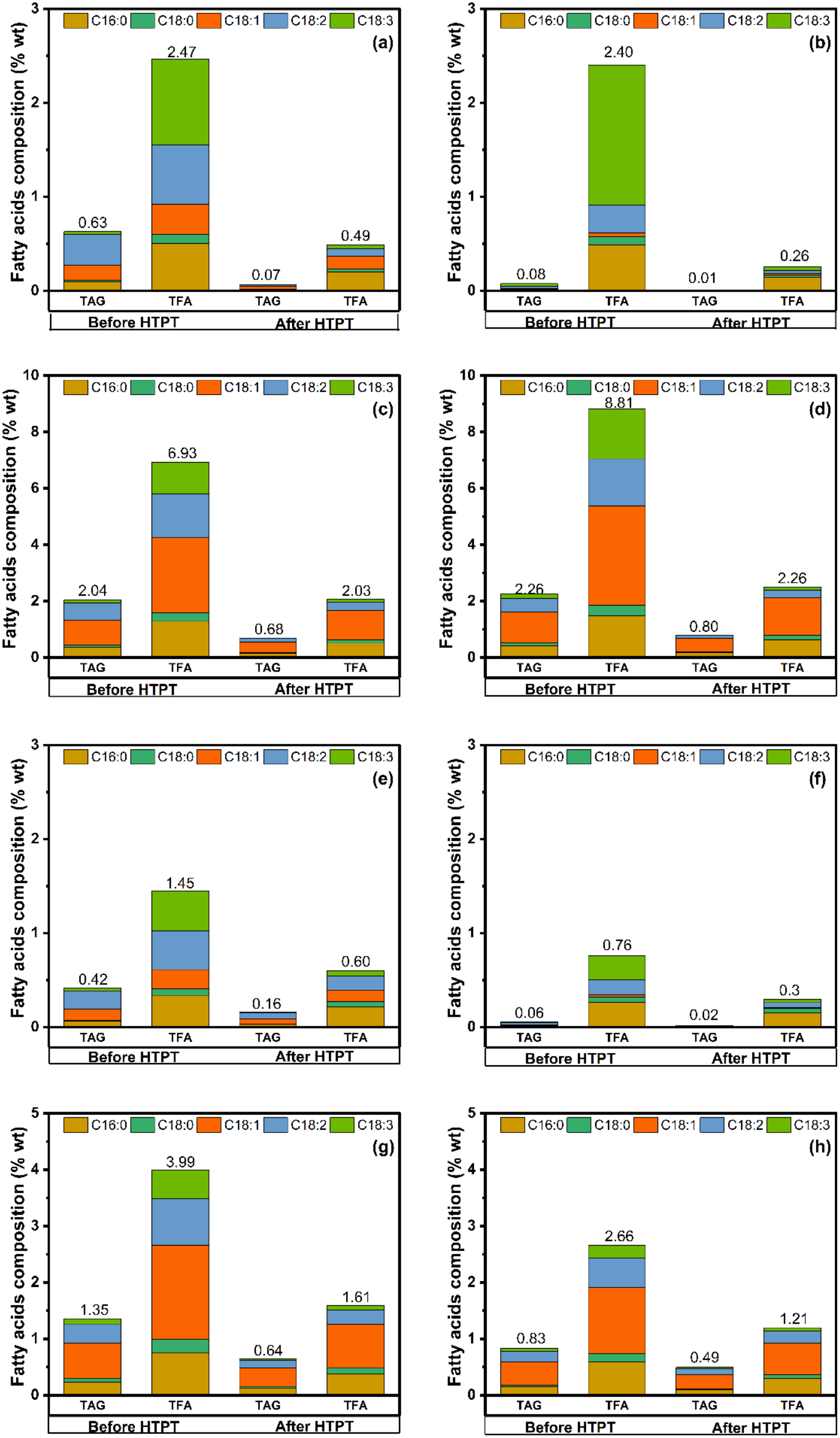
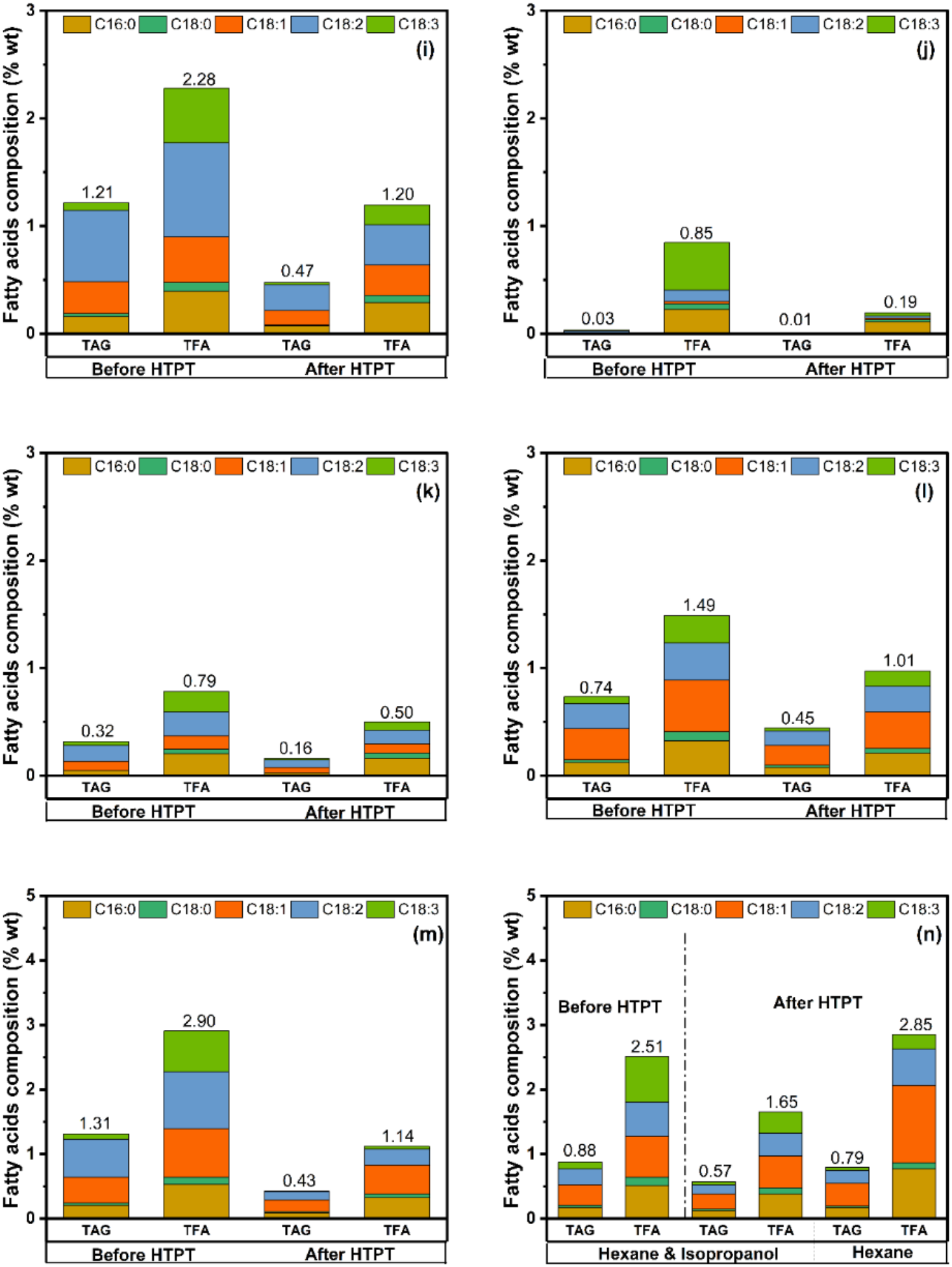
Fatty acid composition of TAG and TFA before and after the hydrothermal pretreatment (HTPT) of selected sorghum genotypes. TX430 Wild type a) Illinois plot 104 and b) Nebraska plot 21 from 2023 harvest; TxHO-2 c) Illinois plot 605 and d) Nebraska plot 14 from 2023 harvest; Rm wild type e) Illinois plot 108 and f) Nebraska plot 11 from 2023 harvest; RmHO-1 g) Illinois plot 106 and h) Nebraska plot 13 from 2023 harvest; TX 430 Wild type i) Illinois and j) Nebraska from 2024 harvest; Rm Wild type and RmHO-1 from k) Illinois and l) Nebraska from 2024; TxHO-2 from m) Illinois and n) Nebraska from 2024 harvest.

To demonstrate this, hexane was used to recover lipids from hydrothermally pretreated biomass, as it is widely used in commercial settings to extract lipids from oilseeds.^28,29^ Hexane extraction of pretreated biomass gave excellent recovery of lipids, particularly TAGs and TFA, outperforming the traditional lipid extraction method (hexane with isopropanol). Hexane extraction showed a 9.5% reduction in TAGs, whereas the hexane/isopropanol method showed a 34.91% reduction (Fig. 2n). Interestingly, with hexane extraction, TFA increased by 13.83% after hydrothermal pretreatment, whereas it decreased by 34.04% with the hexane/isopropanol method (Fig. 2n). Analysis of the fatty acid composition of TAGs and TFA showed decreases in the concentrations of all fatty acids (C16:0, C18:0, C18:1, C18:2, and C18:3) extracted with the hexane/isopropanol method. With hexane extraction, the concentrations of all fatty acids in TFA increased, whereas C18:0, C18:2, and C18:3 decreased slightly in the TAG fraction (Fig. 2n). Of these, C18:3 showed the greatest loss (54.22%) with both lipid extraction methods. The three double bonds in C18:3 make it more prone to thermal oxidation.^30^

Mass loss via volatilization of biomass components during hydrothermal pretreatment and subsequent drying could also explain the increase in TFA. Additionally, hydrothermal pretreatment not only hydrolyzes metabolically engineered hyperaccumulated TAGs to produce glycerol and free fatty acids but can also hydrolyze phospholipids.^31^ In phospholipids, two fatty acid chains and a phosphate group are bound to the glycerol backbone through ester bonds. Like TAG hydrolysis, hydrothermal pretreatment can cleave ester bonds at the first and second carbons of the glycerol backbone, yielding two hydrophobic fatty acids and a hydrophilic phospho-glycerol complex. Hydrolysis of the ester bond between the phosphate group and glycerol is also possible. In either case, phosphate, glycerol, and phospho-glycerol are insoluble in hexane. Therefore, hydrothermal pretreatment releases hexane-soluble fatty acids, thereby increasing total fatty acid recovery.

### 3.3. Semi-integrated bioprocess

#### 3.3.1. Enzymatic hydrolysis of the 2023 harvest

An ethanol titer of at least 40 g/L is an essential criterion for economical distillation in the downstream processing of a 2G biorefinery.^32,33^ Previous studies have shown that fed-batch enzymatic hydrolysis at 25%–30% (w/v) solids loading can yield more than 100 g/L of fermentable sugars (glucose and xylose), potentially reaching a theoretical maximum ethanol titer of 51 g/L, which exceeds the industrial ethanol threshold of 40 g/L.^6^ A semi-integrated bioprocess was employed to reduce enzymatic hydrolysis time and to ferment the enzymatic slurry in a single bioreactor, without solid-liquid separation. At 18 h of enzymatic hydrolysis, sugar yields ranged from 99.17±2.09 g/L to 117.37±6.42 g/L in the 2023 harvest (Fig. 3a and 3b). Although pretreated TxHO-2 biomass from Nebraska had the highest cellulose hydrolysis among the 2023 harvest samples (Fig. 3f), it had the lowest sugar yield (Fig. 3b) because of its lower structural carbohydrate content (Table 2b). With similar cellulose hydrolysis (Fig. 3e), Illinois TxHO-2 produced a 16% higher sugar yield than Nebraska TxHO-2 (Fig. 3a and 3b) because of its higher cellulose content (Table 2a). Cellulose hydrolysis in selected sweet sorghum samples did not exceed 60% (Fig. 3e and 3f). Still, glucose yields were similar to those of Illinois TxHO-2, reflecting their higher cellulose content, which ranged from 40.89±0.36% to 43.53±0.67% (Table 2a). Among the selected 2023 harvest feedstocks, Illinois TX430 produced the highest glucose concentration (78.50 ± 4.34 g/L; Fig. 3a), reflecting its highest cellulose content (45.01 ± 0.37%). These findings provide strong evidence that the structural carbohydrate content primarily determines sugar yields in enzymatic hydrolysis. The highest xylan hydrolysis was observed in Illinois RmHO-1 and its parental genotype (Fig. 3e and 3f); however, the corresponding xylose yields differed slightly (45.44 ± 0.33 g/L and 43.02 ± 0.72 g/L) because of differences in xylan content (Fig. 3a and 3b). Apart from the percentage of structural carbohydrates, other factors, such as cellulose crystallinity and nonproductive enzyme binding to lignin derivatives, may also reduce sugar yield.^34–36^

**Fig 3.**
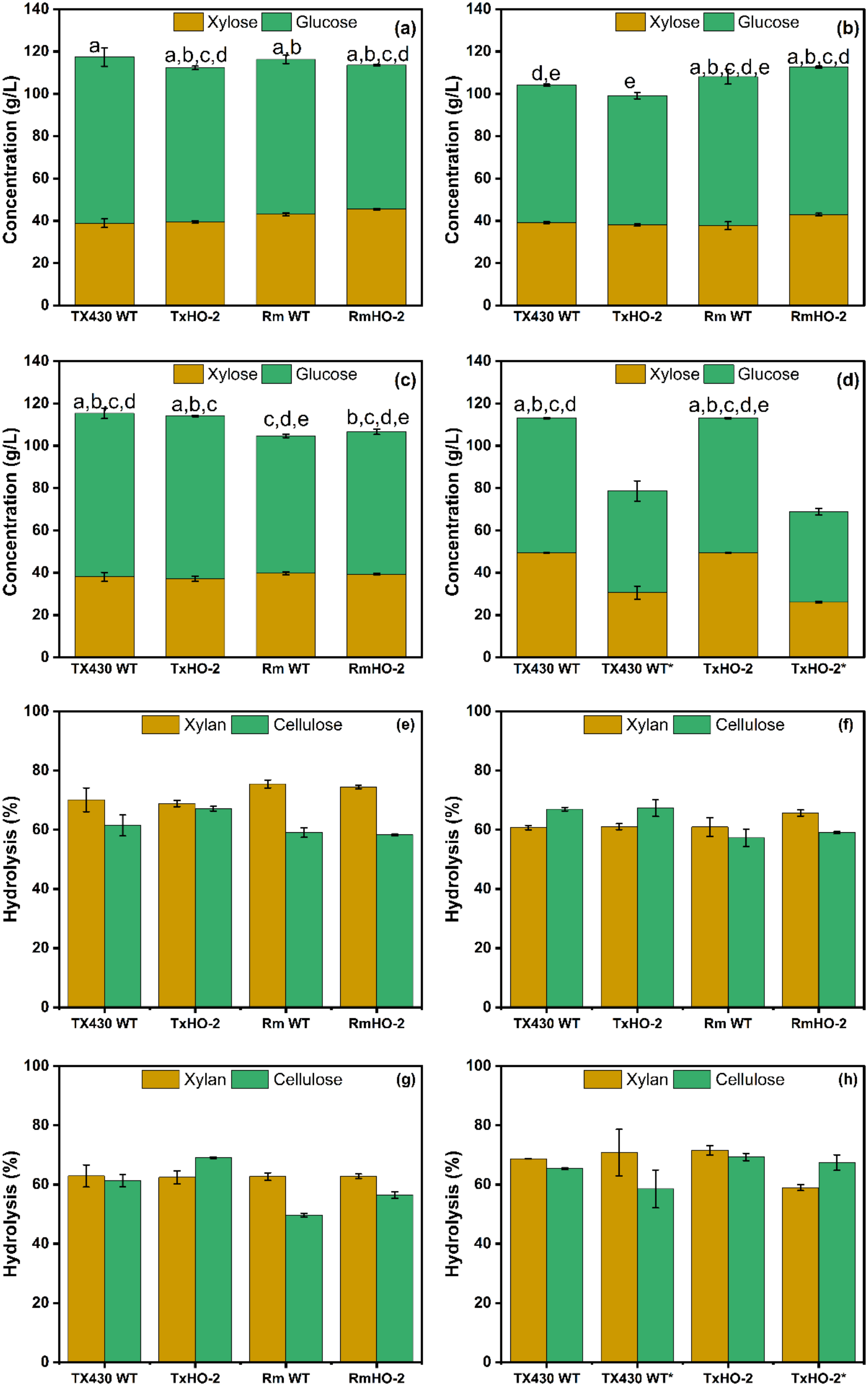
Glucose and xylose yield at 30% (w/v) solid loading of selected sorghum genotypes from a) Illinois and b) Nebraska 2023 harvest and c) Illinois and d) Nebraska 2024 harvest, with accounting for their corresponding cellulose and xylan conversion efficiencies in e, f, g, **h.** *Indicates hydrolysis conducted at 20% (w/v) solid loading. Bars that do not share a letter are significantly different.

**Table 2.** Compositional analysis of hydrothermally pretreated bagasse samples of wild-type and transgenic genotypes from the 2023 Illinois harvest.

| **Composition (%)** | **TX430<br>Plot No. 104** | **TxHO-2 Plot No. 605** | **Ramada<br>Plot No. 108** | **RMHO-1 Plot No. 106** |
|---|---|---|---|---|
| Cellulose | 45.01±0.37 | 38.07±0.91 | 43.53±0.67 | 40.89±0.36 |
| Hemicellulose | 24.44±0.24 | 25.57±0.89 | 26.06±0.22 | 28.02±0.25 |
| *Xylan* | *19.02±0.23* | *19.67±0.57* | *19.69±0.05* | *21.15±0.27* |
| *Arabinose* | *2.05±0.01* | *2.44±0.17* | *2.35±0.01* | *2.65±0.01* |
| *Acetic acid* | *3.36±0.01* | *3.45±0.16* | *4.01±0.17* | *4.22±0.01* |
| Acid-insoluble lignin | 18.34±0.34 | 20.83±0.80 | 19.82±1.12 | 21.56±0.47 |

**Table 2b.** Compositional analysis of hydrothermally pretreated bagasse samples of wild-type and transgenic genotypes from the 2023 Nebraska harvest.

| **Composition (%)** | **TX430<br>Plot No. 21** | **TxHO-2 Plot No. 14** | **Ramada<br>Plot No. 11** | **RMHO-1<br>Plot No. 13** |
|---|---|---|---|---|
| Cellulose | 35.12±0.25 | 32.60±0.66 | 43.09±0.31 | 41.35±0.25 |
| Hemicellulose | 28.83±0.09 | 28.04±0.04 | 28.78±0.15 | 30.51±0.40 |
| *Xylan* | *22.11±0.10* | *21.36±0.36* | *21.17±0.02* | *22.58±0.13* |
| *Arabinose* | *2.76±0.17* | *3.03±0.33* | *2.84±0.16* | *3.01±0.16* |
| *Acetic acid* | *3.95±0.01* | *3.64±0.01* | *4.76±0.01* | *4.91±0.15* |
| Acid-insoluble lignin | 21.27±0.30 | 24.59±0.31 | 18.74±0.13 | 19.36±0.50 |

**Table 2c.** Compositional analysis of hydrothermally pretreated bagasse samples of wild-type and transgenic genotypes from the 2024 Illinois harvest.

| **Composition (%)** | **TX430** | **TxHO-2** | **Ramada** | **RMHO-1** |
|---|---|---|---|---|
| Cellulose | 44.33±0.92 | 39.17±0.85 | 45.61±1.45 | 41.69±0.16 |
| Hemicellulose | 27.69±0.48 | 27.12±0.23 | 29.54±0.83 | 29.23±0.12 |
| *Xylan* | *20.72±0.32* | *20.36±0.17* | *21.79±0.55* | *21.49±0.09* |
| *Arabinose* | *3.52±0.01* | *3.55±0.01* | *3.43±0.17* | *3.53±0.01* |
| *Acetic acid* | *3.44±0.15* | *3.20±0.15* | *4.30±0.17* | *4.21±0.01* |
| Acid-insoluble lignin | 17.70±0.54 | 19.41±0.76 | 18.26±0.50 | 18.52±1.56 |

**Table 2d.**
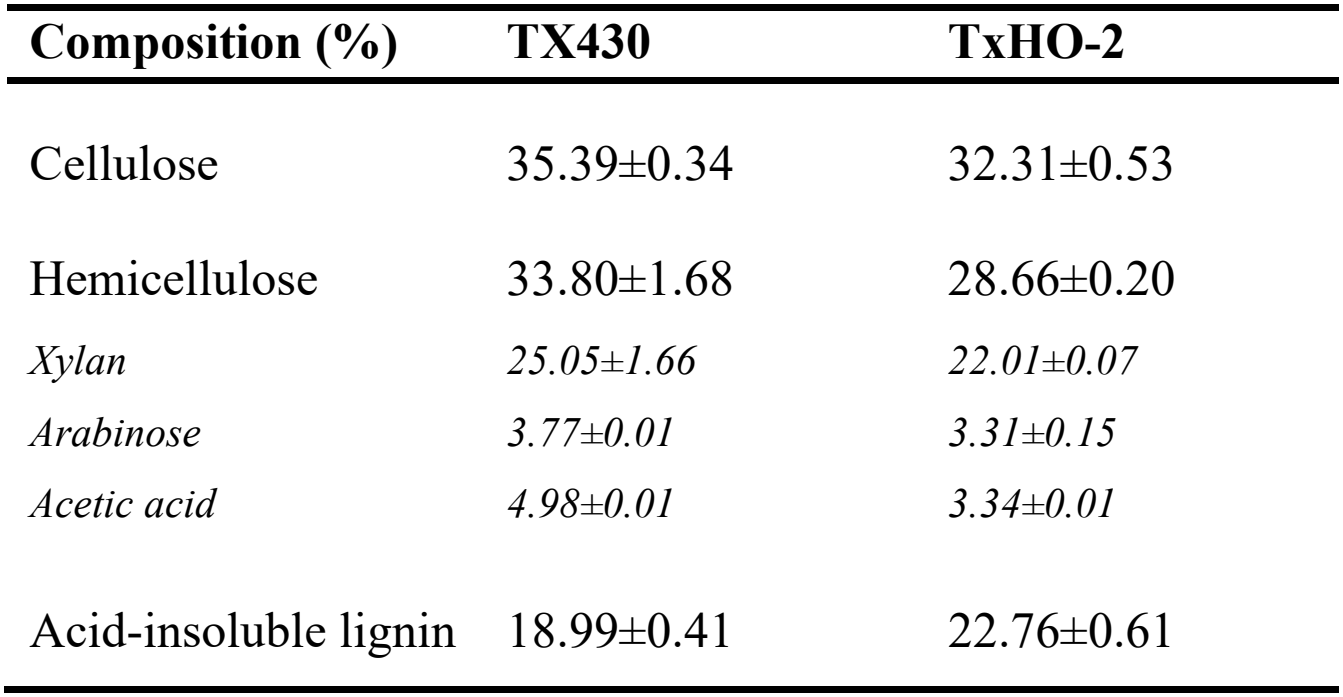
Compositional analysis of hydrothermally pretreated bagasse samples of wild-type and transgenic genotypes from the 2024 Nebraska harvest.

#### 3.3.2. Enzymatic hydrolysis of the 2024 harvest

Unlike the 2023 harvest samples, enzymatic hydrolysis of the 2024 harvest samples was completed within 10 h, with negligible differences in sugar yields among corresponding genotypes between the two harvest years. This was made possible by increasing the initial solids loading to 20% (w/v). Hydrothermally pretreated wet solids were used directly for enzymatic hydrolysis, without drying, at an initial solids loading of 20% (w/v). Meanwhile, pretreated wet solids from the remaining hydrothermal pretreatment reactors were partially dried to ≤10% (w/w) moisture and added to reach a 30% (w/v) solids loading for 4 h of hydrolysis. For the 2024 harvest, sugar yields ranged from 104.67 ± 0.02 g/L to 115.36 ± 4.45 g/L after 10 h of enzymatic hydrolysis (Fig. 3c and 3d). The sugar yields were similar to those of the 2023 harvest samples, with a negligible difference of 2-7 g/L (Fig. 3a to 3d). For example, the sugar yields for Illinois TX430 in the 2023 and 2024 harvest years were 115.36 ± 4.45 g/L and 117.37 ± 6.42 g/L, respectively (Fig. 3a and 3c). Thus, enzymatic hydrolysis time was reduced without affecting sugar yield, and partially drying wet solids to ≤10% (w/w) moisture saves energy compared with overnight drying. Moreover, the 4 h required to hydrolyze 20% (w/v) solids is offset by the shorter drying time for wet solids.

As with the 2023 harvest samples, Illinois TX430 yielded the highest sugar release among all 2024 harvest samples (Fig. 3c and 3d), likely due to similar structural carbohydrate content, and the difference in sugar yield relative to its transgenic genotype (TxHO-2) was negligible (Fig. 3c). Regardless of harvest year, structural carbohydrate content of the pretreated biomass, or hydrolysis efficiency, sugar yields did not differ substantially between transgenic genotypes and their parental genotypes. Additionally, among all genotypes, sugar yields for TX430 and TxHO-2 in the 2024 Illinois harvest were not statistically different (p>0.05) from those in the 2023 harvest, indicating that bioprocess efficiency was not affected by crop year.

In addition to sugars (glucose and xylose), the enzymatic slurry contained several compounds, including furfural, 5-HMF, acetic acid, formic acid, and phenolic compounds, which are generally considered fermentation inhibitors.^6^ Among them, acetic acid and furfural were the predominant inhibitors in the enzymatic slurry, ranging from 4.03±0.06 g/L to 6.79±1.02 g/L and from 1.11±0.02 g/L to 1.87±0.02 g/L, respectively. Acetic acid is an intrinsic inhibitor produced from the hydrolysis of acetylated xylan, and furfural is a decomposition product of pentose sugars.^6^ 5-HMF, a glucose decomposition product, was <0.08 g/L in enzymatic slurries from 2024 harvest samples, whereas it was not observed in 2023 harvest samples, likely because it volatilized during drying of the pretreated biomass. The negligible levels of sugar decomposition products, together with high sugar yields, demonstrate the effectiveness of hydrothermal pretreatment for deconstructing lignocellulosic biomass.

#### 3.3.3. Fermentation of sweet sorghum background

The wild-type (Ramada) sweet sorghum and its transgenic genotype (RmHO-1) from the 2023 Illinois and Nebraska harvests achieved the industrial ethanol titer threshold of >40 g/L (Fig. 4a to 4d). Ethanol titers did not differ significantly between the wild type (47.71±1.17 g/L) and transgenic sweet sorghum (47.82±0.52 g/L) harvested from Nebraska (Fig. 4c and 4d).

**Fig. 4.**
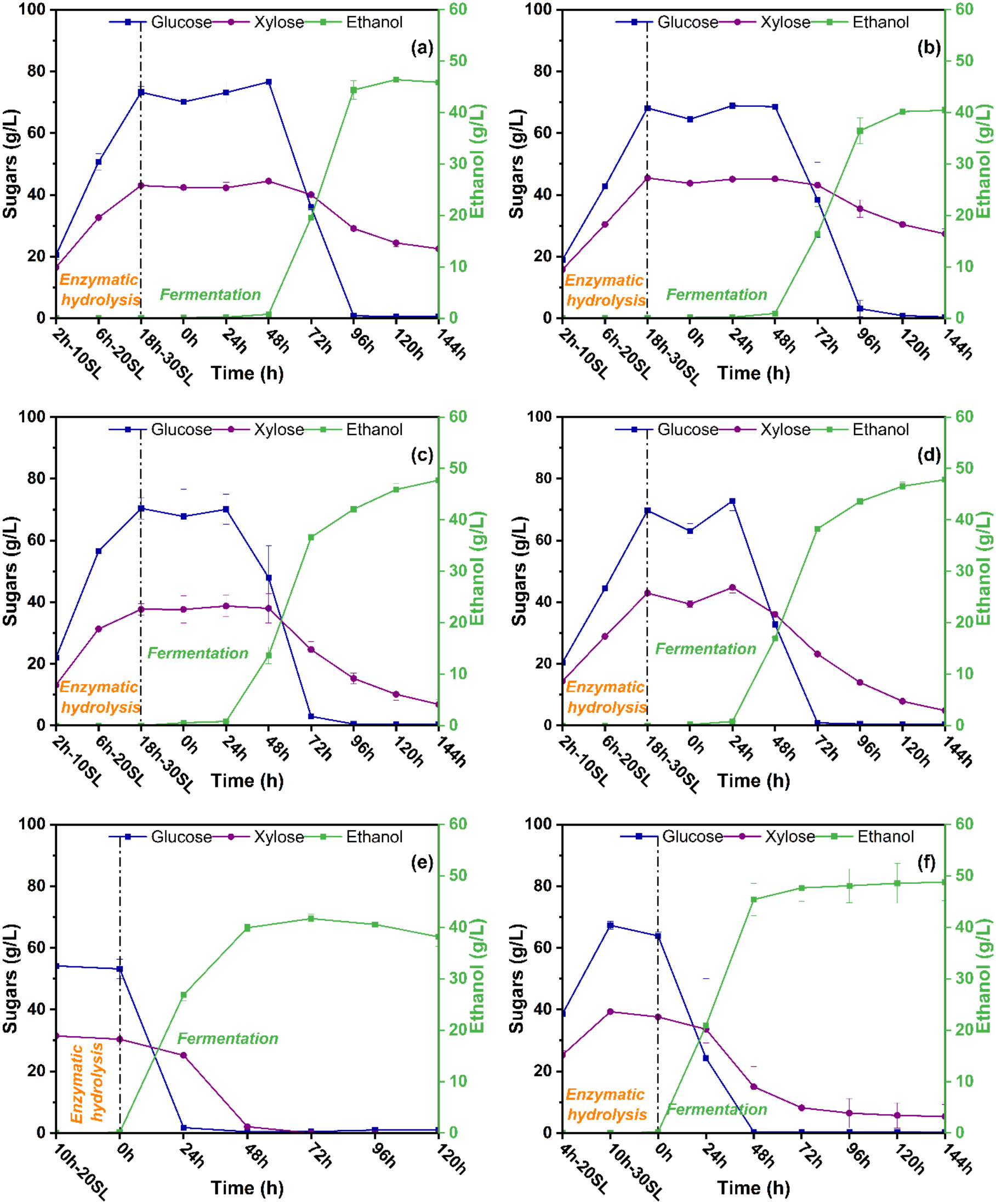
Fermentation profiles of selected sweet sorghum genotypes in the semi-integrated bioprocess. a) Rm wild type plot 108 and b) RmHO-1 plot 106 from 2023 Illinois harvest; c) Rm wild type plot 11 and d) RmHO-1 plot 13 from 2023 Nebraska harvest; e) Rm wild type and f) RmHO-1 from 2024 Illinois harvest. **†e) semi-integrated bioprocess conducted at 20% (w/v) solid loading.**

Ethanol titers were slightly lower in Illinois samples, with residual xylose concentrations ranging from 23.56 to 28.52 g/L at the end of fermentation (Fig. 4a and 4b). Although acetic acid concentrations were similar across all sweet sorghum samples from the 2023 harvest, furfural concentrations were 15.94-20.42% higher in Illinois samples (Fig. S2a to S2d). Additionally, relative concentrations of phenolic compounds, such as 1-O-trans-p-Coumaroylglycerol, 4-Vinylphenol, 2-hydroxybenzoic acid, ferulic acid, Hydrocaffeic acid, and Hydroquinone, were also higher in Illinois samples (Fig. S3). The complete phenolic composition is presented in Table S5. The longer lag phase in the Illinois samples therefore strongly suggests that phenolic compounds and furfural inhibited yeast growth during fermentation. No lag phase was observed in IL-RmHO-1 from the 2024 harvest (Fig. 4f), and it showed higher ethanol productivity than all other sweet sorghum samples due to the lowest furfural concentration of 1.17 ± 0.01 g/L (Fig. S2g). For example, the industrial ethanol titer threshold was reached at 48 h of fermentation in Illinois RmHO-1 of the 2024 harvest. In contrast, it took 96-120 h for all other sweet sorghum samples to reach an ethanol titer of 40 g/L (Fig. 4a to 4d). Among all sweet sorghum samples, only Illinois RmHO-1 from the 2024 harvest showed complete furfural consumption (Fig. S2g). Under anaerobic conditions, yeast converts furfural to the less toxic furfuryl alcohol.^37^ A gradual decrease in furfural was observed during the fermentation of all sweet sorghum samples.

An important finding was that when the furfural concentration decreased to ≤1.2 g/L during fermentation, ethanol production increased 17- to 25-fold (Fig. 4a to 4f and Fig. S2a-S2h). Notably, during the 2024 Ramada wild-type fermentation, one replicate showed a 120 h lag phase; furfural concentration decreased to 1.03 g/L at 144 h, and the corresponding ethanol titer increased from 2.3 g/L to 26.68 g/L (Fig. S4a). In another replicate, furfural concentration decreased to 1.03 g/L at 96 h, by which time 36.07 g/L ethanol had been produced, a 10-fold increase compared with the 72 h fermentation (Fig. S4b). Finally, an industrial ethanol titer (40.3 g/L) was attained at 120 h, and a maximum ethanol titer of 41.09 g/L was observed at 144 h (Fig. S4b). These results demonstrate that once yeast detoxifies furfural, it can enter the exponential (log) phase and produce ethanol. However, reproducible fermentation is essential for scale-up; therefore, the solids loading in enzymatic hydrolysis was reduced to 20% (w/v) to lower inhibitor concentrations, which yielded ∼40 g/L ethanol within 48 h of fermentation and a maximum ethanol titer of 41.68 g/L at 72 h with complete consumption of sugars (Fig. 4e).

#### 3.3.4. Fermentation of grain sorghum background

Unlike the sweet sorghum samples, wild-type and transgenic grain-background samples harvested in Illinois exhibited better fermentability than those from Nebraska (Fig. 5a-5h). At 48 h of fermentation, the industrial ethanol titer threshold was reached, with ethanol productivity ranging from 0.86 to 1.15 g/L/h. The lower furfural concentration in the fermentation medium of Illinois grain sorghum samples is one reason for better fermentability (Fig. S5a to S5h); among the sweet sorghum samples, a similarly low furfural concentration was observed only in 2024 Illinois RmHO-1, which reached an ethanol productivity of 0.95 g/L/h (Fig. 4f and Fig. S2g).

**Fig. 5.**
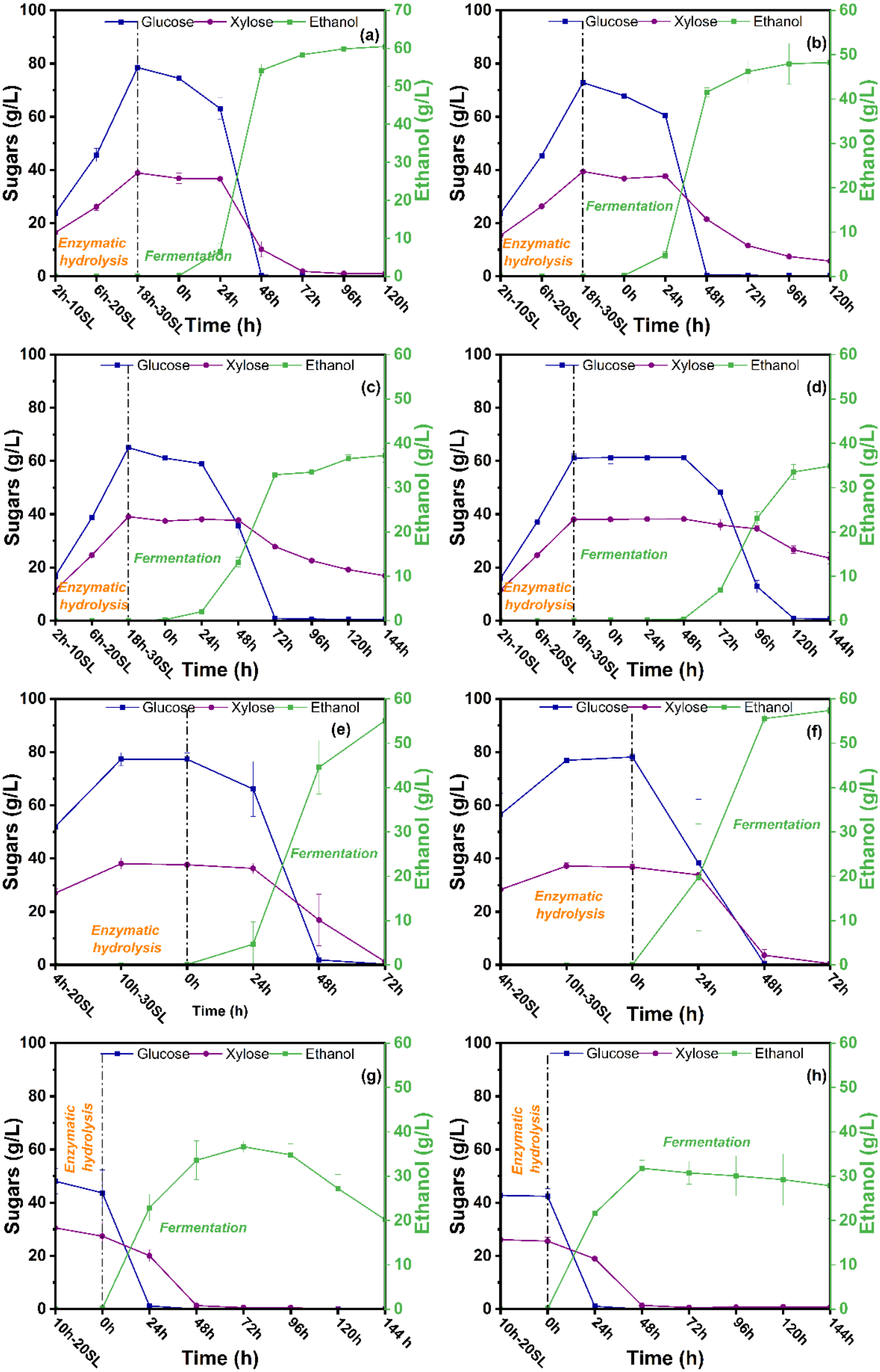
Fermentation profiles of selected sorghum genotypes from the TX430 background in the semi-integrated bioprocess. a) TX430 wild type plot 104 and b) TxHO-2 plot 605 from 2023 Illinois harvest; c) TX430 wild type plot 21 and d) TxHO-2 plot 14 from 2023 Nebraska harvest; e) TX430 wild type and f) TxHO-2 from 2024 Illinois harvest; g) TX430 wild type and h) TxHO-2 from 2024 Nebraska harvest. **† (g and h) semi-integrated bioprocess conducted at 20% (w/v) solid loading.**

Glucose, xylose, and furfural were completely consumed at 72 h, producing 55.11 ± 0.89 g/L and 57.40 ± 0.63 g/L ethanol from wild-type and transgenic grain sorghum samples, respectively, from the 2024 Illinois harvest (Fig. 5e and 5f). Glucose and xylose, but not furfural, were completely consumed in wild-type and transgenic grain sorghum samples from the 2023 Illinois harvest, producing 60.51 ± 0.96 g/L and 48.24 ± 4.65 g/L ethanol, respectively (Fig. 5a and 5b). Although transgenic grain sorghum samples from both harvest years had similar furfural concentrations, ethanol production in the 2023 harvest was lower, likely due to higher fatty acid concentrations.^25^ Lipid accumulation in transgenic grain sorghum was 2.4 times higher in the 2023 harvest than in the 2024 harvest (Fig. 1a, 1b, 1e, and 1f). After hydrothermal pretreatment, the lipid content of 2023 Illinois transgenic sorghum bagasse (TxHO-2) decreased from 6.93 ± 1.61% to 2.03 ± 1.61%, whereas in the 2024 harvest, it decreased from 2.90 ± 0.11% to 1.14 ± 0.05% (Fig. 2c and 2m). As discussed in Section 3.2, the reduction in lipid content measured by the traditional (hexane/isopropanol) method after hydrothermal pretreatment is attributed to lipid solubility in the aqueous phase (a mixture of isopropanol and aqueous sodium sulfate). Consequently, water-soluble forms of fatty acids, such as fatty acid salts and amines, dissolve in the enzymatic slurry and inhibit yeast metabolism during fermentation. Higher levels of phenolic compounds may also have affected ethanol production (Tables S6 and S7). However, yeast can tolerate combinations of acetic acid, furfural, formic acid, fatty acids, and phenolic compounds up to certain concentrations while producing ethanol.^38–40^ Higher concentrations of these inhibitors could lead to lower ethanol titers, particularly because ethanol itself is inhibitory (product inhibition).

Compared with Illinois harvests, lower ethanol titers (34 and 37 g/L) were observed in 2023 Nebraska grain sorghum samples (Fig. 5c and 5d), and no ethanol was produced in 2024 (Fig. S6a and S6b). A 31.17 ± 2.58% higher acetic acid concentration is one reason for the observed inhibition of fermentation in the 2024 Nebraska samples (Fig. S5g and S5h).

Additionally, phenolic compounds such as syringaldehyde, p-hydroxyphenylacetic acid, ferulic acid, 2,3-dihydroxybenzoic acid, 4-hydroxybenzaldehyde, and 3-hydroxy-4-methoxybenzaldehyde were present at higher levels in the 2024 Nebraska samples (Fig. S7 and Table S7). Reducing the solids loading to 20% (w/v) reduced the inhibitory effect of acetic acid and phenolic compounds, resulting in ethanol titers of 36.61 ± 1.24 and 31.76 ± 1.79 g/L at 48 h in the 2024 Nebraska samples (Fig. 5g and 5h). Acetic acid concentrations became similar to those of the 2023 Nebraska fermentation medium when the solids loading of Nebraska 2024 harvest samples was reduced to 20% (w/v) (Fig. S5a-S5f). The gradual increase in acetic acid until the maximum ethanol titer was reached reflects continuous hemicellulose hydrolysis during fermentation. A sudden increase in acetic acid at and after the optimal fermentation time results from ethanol reassimilation, which triggers acetic acid production.^41–43^ For example, a gradual increase in acetic acid was observed along with sugars in unfermented wild-type grain sorghum at 30% (w/v) solids loading in the 2024 Nebraska harvest (Fig. S5g). In contrast, at 20% (w/v) solids loading, a sudden increase in acetic acid from 4.54 to 7.38 g/L (Fig. S5f) between 48 and 72 h of fermentation was due to the near-complete consumption of sugars (glucose and xylose) by 48 h, which forced the yeast to reassimilate ethanol for growth, producing acetic acid.

### 3.4. Mass Balance

For clarity, the mass balance is presented on the basis of 10 kg of fresh sorghum. Processing 10 kg of transgenic sorghum, TxHO-2 from the 2024 Nebraska harvest, yields 2.25 kg of juice and 7.27 kg of wet bagasse, resulting in a 4.77% process loss. Juice contains 0.004 kg of TFA and 0.065 kg of sugar (sucrose, glucose, and fructose). After washing to remove residual sugars from the wet bagasse, 1.66 kg of bagasse remained on an oven-dry weight basis, containing 0.041 kg TFA, 0.54 kg cellulose, and 0.32 kg xylan. After a 6.41% post-pretreatment loss, 1.56 kg of biomass remained, comprising 0.044 kg TFA, 0.5 kg cellulose, and 0.34 kg xylan. In enzymatic hydrolysis, 69.31% of the cellulose and 71.52% of the xylan were converted to 0.35 kg of glucose and 0.24 kg of xylose, respectively. Accounting for 0.47 g_p_/g_s_ ethanol yield in the subsequent fermentation, 0.28 kg (0.35 L) of ethanol was produced from bagasse. Juice was not fermented because juice fermentation is an established industrial process; instead, the same 0.47 gp/gs ethanol yield was accounted for in the mass balance, yielding 0.03 kg (0.038 L) of ethanol. One ton of fresh transgenic sorghum can yield 30.79 kg (39 L) of ethanol (27.78 kg from bagasse and 3.01 kg from juice) and 4.82 kg of TFA (4.45 kg from bagasse and 0.37 kg from juice). At a crop yield of 20.57 tons/ha, 99.24 kg of TFA and 802.81 L of ethanol can be produced (Fig. 6). Mass-balance yields for all other sorghum genotypes are presented in Table S9. Transgenic sorghum genotypes harvested in 2023 from Illinois and Nebraska can yield higher TFA/ha than those harvested in 2024 due to greater lipid accumulation. Among all transgenic sorghum genotypes, TxHO-2 from the 2023 Nebraska harvest could yield the highest TFA, at 652 kg/ha (0.65 tons/ha), close to the lipid yield of soybean (∼0.7 tons/ha).

**Fig. 6.**
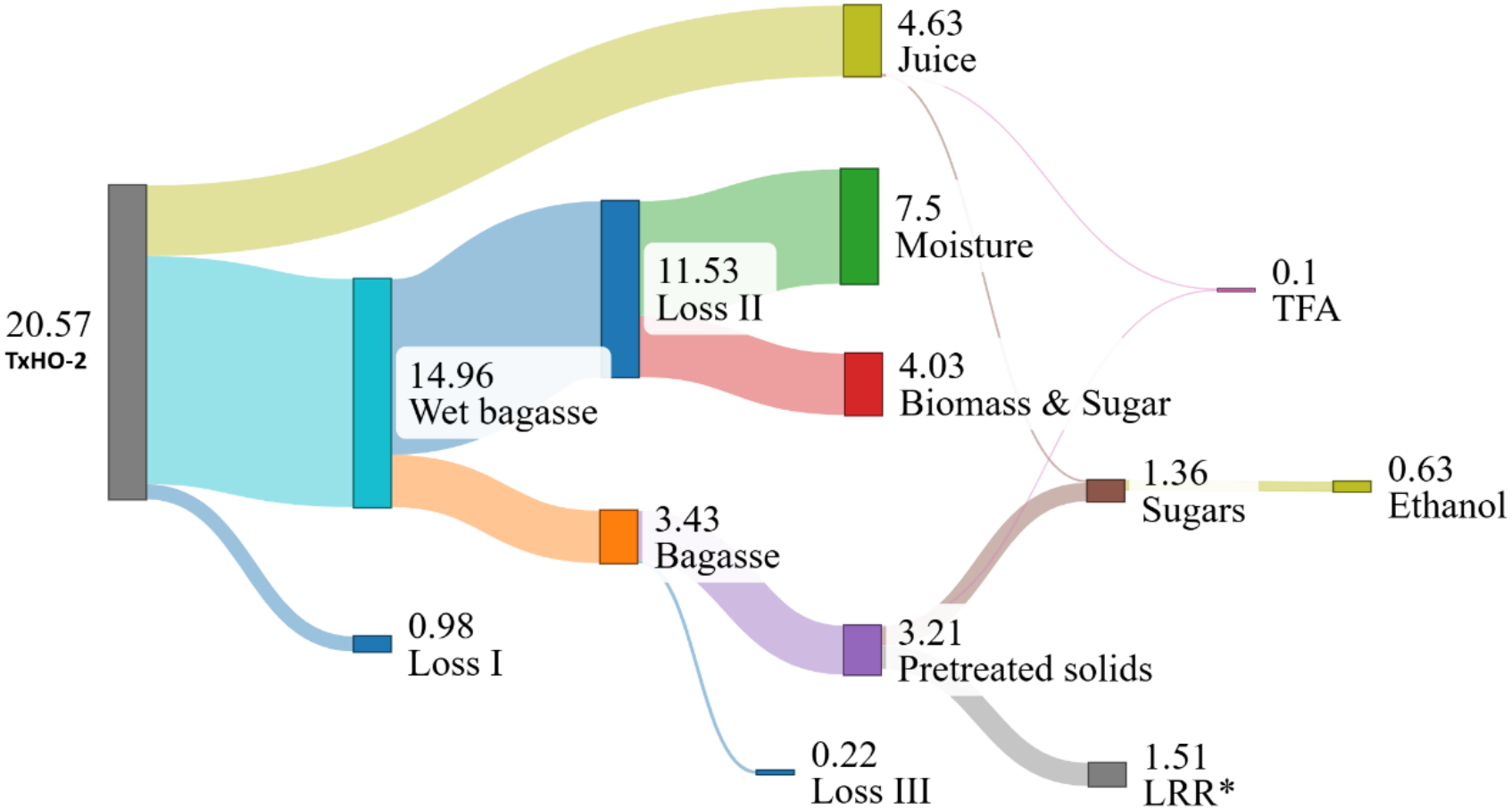
Mass balance analysis of transgenic, TxHO-2, sorghum harvested from Nebraska in 2024. Loss I: Process loss while juicing; Loss II: Biomass and residual sugar loss during washing, and moisture loss during drying; Loss III: Post-pretreatment loss, including volatilization and handling during pretreatment; LRR*: Lignin-rich residue.

Transgenic genotypes showed a slight reduction in ethanol yield per hectare compared with their parental genotypes, attributable to a crop-yield penalty and the redirection of metabolic carbon flux from storage sugars toward lipids. However, expressing TFA and ethanol yields as energy density, based on their heats of combustion (calorific values) in joules (J), could better demonstrate the difference in energy potential between transgenic crops and their parental genotypes.

The lower heating value (LHV), the usable heat available to combustion engines after accounting for the energy lost to water vapor, was used to estimate the calorific values of TFA and ethanol, as these are intended for fuel applications.^44^ The combustion energy of fatty acids varies with their carbon chain length and the number of hydrogen atoms. For example, the calorific values of C16:0, C18:0, C18:1, C18:2, and C18:3 are 38.76 MJ/kg, 38.2 MJ/kg, 37.9 MJ/kg, 37.5 MJ/kg, and 37.1 MJ/kg, respectively.^45^ A TFA yield of 652.7 kg/ha from 2023 Nebraska TxHO-2 corresponds to an energy density of 24.7 GJ/ha, calculated from a TFA composition of 16.71% C16:0, 4.32% C18:0, 39.91% C18:1, 18.95% C18:2, and 20.08% C18:3; together with 31.6 GJ/ha from an ethanol yield of 1174.60 kg/ha, this gives a total of 56.3 GJ/ha. By comparison, wild-type TX430 has a combined TFA and ethanol energy density of 62.5 GJ/ha. A crop-yield penalty of 5.98 tons/ha in Nebraska TxHO-2 was the main reason for the 6.2 GJ reduction in energy density. A similar pattern was observed in all other transgenic genotypes compared with their parental genotypes, except RmHO-1 from the 2023 Illinois harvest, which showed an energy density 11 GJ/ha higher than its parental genotype, mainly due to a negligible crop yield penalty of 0.1 tons/ha. Hence, the metabolic engineering strategy of redirecting carbon flux from storage sugars to lipids successfully increased sorghum energy density in the RmHO-1 genotype from the 2023 Illinois harvest. Minimizing the crop-yield penalty in transgenic genotypes could ultimately improve the energy potential of all other transgenic sorghum genotypes.

## 4. Conclusions

TxHO-2 and RmHO-1 were the highest lipid-accumulating transgenic genotypes from grain (TX430) and sweet (Ramada) sorghum backgrounds across all harvest years and locations. Lipid accumulation was lower in the 2024 harvest samples likely due to differences in agronomic conditions. Hydrothermal pretreatment increased total fatty acid recovery by 1.13-fold relative to untreated biomass by hydrolyzing TAGs and phospholipids to free fatty acids. Hexane extraction outperformed the traditional hexane/isopropanol method, resulting in complete lipid recovery from pretreated biomass. Among the transgenic genotypes, TxHO-2 from the 2023 Illinois and Nebraska harvests yielded the highest TFA, at 0.49 and 0.65 tons/ha, respectively. Despite differences in cellulose and xylan hydrolysis efficiency, sugar yields did not differ substantially across sorghum genotypes, harvest locations, or years. Differences in sugar yield from enzymatic hydrolysis were also negligible between wet and dry solids. Using wet solids reduces hydrolysis duration and improves process economics by eliminating the drying step. Illinois-harvested sorghum genotypes fermented better than Nebraska-harvested genotypes because they had lower inhibitor concentrations. For samples that did not ferment, reducing the solids loading in the semi-integrated bioprocess lowered inhibitor concentrations and improved fermentation efficiency, including complete consumption of glucose and xylose and increased ethanol productivity. Despite the higher energy density of RmHO-1, the higher-TFA-accumulating TxHO-2 genotype could produce a higher SAF yield per hectare.

## Author contributions

**Bioprocessing—**Narendra Naik Deshavath: Conceptualization, methodology, investigation, data curation, and writing the original draft. Mounika Durga Nenavath: Investigation. Vijay Singh: Funding acquisition, data validation, supervision, and writing – review and editing.

**Feedstock—**Kiyuol Park: Biomass resources, investigation, formal analysis, data validation, review, and editing. Edgar B. Cahoon: Funding acquisition, data validation, review, and editing. Chunhwa Jang: Biomass resources, investigation, review, and editing. Jung Woo Lee: Biomass resources and investigation. DoKyoung Lee: Funding acquisition, review, and editing.

## Data availability

All experimental data generated in this study are provided in the manuscript. Raw data for figures and tables will be made available at CABBI (https://cabbi.bio/datasets/) and in the Illinois Data Bank (https://databank.illinois.edu/) upon acceptance.

## Acknowledgments

This work was funded by the DOE Center for Advanced Bioenergy and Bioproducts Innovation, U.S. Department of Energy, Office of Science, Biological and Environmental Research Program under Award Number DE-SC0018420. Any opinions, findings, and conclusions or recommendations expressed in this publication are those of the author(s) and do not necessarily reflect the views of the U.S. Department of Energy. The authors thank Novozymes North America, USA, for providing the cellulase (NS22257) and hemicellulase (NS22244). The authors thank Poonam Sharma and Yashna Chokkarapu for help with biomass juicing and washing. The authors thank Kristen K. Eilts for assistance with HPLC analysis and the Roy J. Carver Biotechnology Center at UIUC for GC-MS analysis of phenolic compounds. The authors thank Tara J. Nazarenus and Mengyuan Wang for their help with GC-FID analysis.

