## Supplemental information for "Field-to-fuel processing of metabolically engineered oil sorghum for 2G bioethanol production and oil recovery"

***Corresponding author**

**Prof. Vijay Singh**

E-mail: vsingh@illinois.edu

Tel: +1 (217) 333-9510

**Table S1a** Compositional analysis of wild type bagasse samples from TX430 background 2023 Illinois harvest

| **Composition (%)** | **Plot No. 104** | **Plot No. 207** | **Plot No. 305** | **Plot No. 403** | **Plot No. 504** | **Plot No. 608** |
| --- | --- | --- | --- | --- | --- | --- |
| Extractive  *Hexane*  *Water*  *Ethanol* | 15.68  *3.07*  *2.20*  *10*.*39* | 15.39  *3.12*  *9.05*  *3.21* | 14.74  *3.34*  *8.73*  *2.65* | 15.18  *4.69*  *7.85*  2.62 | 14.92  *3.43*  *8.99*  *2.49* | 14.93  *2.89*  *8.79*  *3.24* |
| Cellulose | 39.84±0.87 | 37.15±0.33 | 37.75±0.67 | 35.90±0.93 | 39.82±0.85 | 38.40±0.18 |
| Hemicellulose  *Xylan*  *Arabinose*  *Acetic acid* | 20.23±0.90  *14.56±0.73*  *2.37±0.18*  *3.29±0.20* | 22.10±1.01  *16.01±0.83*  *2.65±0.11*  *3.43±0.10* | 21.10±0.53  *15.08±0.53*  *2.31±0.10*  *3.70±0.14* | 21.41±1.20  *15.05±1.14*  *2.44±0.14*  *3.91±0.08* | 20.54±0.89  *14.58±0.63*  *2.39±0.20*  *3.55±0.24* | 20.89±0.59  *15.18±0.65*  *2.39±0.04*  *3.31±0.01* |
| Acid-insoluble lignin | 14.71±0.28 | 12.51±0.06 | 16.13±0.43 | 16.09 ±0.41 | 14.88±0.05 | 15.58±0.46 |

**Table S1b** Compositional analysis of **TxHO-1** bagasse samples from TX430 background 2023 Illinois harvest

| **Composition (%)** | **Plot No. 102** | **Plot No. 205** | **Plot No. 306** | **Plot No. 401** |
| --- | --- | --- | --- | --- |
| Extractive  *Hexane*  *Water*  *Ethanol* | 19.99  *5.63*  *10.67*  *3.69* | 19.47  *4.68*  *10.74*  4.04 | 18.01  *5.36*  *9.32*  *3..32* | 10.72  *3.04*  *4.76*  2.91 |
| Cellulose | 35.88±0.67 | 34.98±0.76 | 35.23±0.15 | 39.14±0.55 |
| Hemicellulose  *Xylan*  *Arabinose*  *Acetic acid* | 17.90±1.15  *14.39±0.91*  *0.34±0.12*  *3.15±0.14* | 18.83±1.18  *15.12±0.91*  *0.28±0.13*  *3.41±0.13* | 19.09±0.41  *15.28±0.57*  *0.35±0.11*  *3.45±0.12* | 20.37±1.09  *16.46±1.03*  *0.30±0.12*  *3.60±0.12* |
| Acid-insoluble lignin | 14.28±0.79 | 14.85±0.26 | 16.44±0.0.13 | 17.42±0.60 |

**Table S1c** Compositional analysis of **TxHO-2** bagasse samples from TX430 background 2023 Illinois harvest

| **Composition (%)** | **Plot No. 101** | **Plot No. 206** | **Plot No. 308** | **Plot No. 404** | **Plot No. 502** | **Plot No. 605** |
| --- | --- | --- | --- | --- | --- | --- |
| Extractive  *Hexane*  *Water*  *Ethanol* | 18.82  *5.88*  *9.74*  *3.19* | 18.31  *7.06*  *8.40*  *2.84* | 18.22  *5.96*  *8.59*  *3.66* | 18.49  *5.95*  *10.00*  *2.53* | 19.40  *5.78*  *9.95*  3.65 | 20.42  *6.46*  *11.33*  *2.62* |
| Cellulose | 32.57±2.14 | 32.66±0.74 | 33.25±0.90 | 32.93±0.26 | 32.90±0.56 | 33.11±0.46 |
| Hemicellulose  *Xylan*  *Arabinose*  *Acetic acid* | 20.77±1.46  *15.62±1.88*  *1.95±0.15*  *3.19±0.26* | 21.29±0.38  *15.91±0.35*  *2.14±0.08*  *3.24±0.14* | 20.96±1.15  *15.79±0.94*  *2.00±0.21*  *3.16±0.01* | 20.36±0.86  *16.98±0.88*  *ND*  *3.37±0.02* | 20.81±1.21  *15.62±1.01*  *2.05±0.19*  *3.13±0.01* | 18.59±1.13  *15.43±1.01*  *ND*  *3.15±0.12* |
| Acid-insoluble lignin | 12.25±0.41 | 12.48±0.38 | 13.49±0.83 | 13.22 ±0.75 | 12.36±0.23 | 11.64±0.23 |

**Table S1d** Compositional analysis of **TXHO-3** bagasse samples from TX430 background 2023 Illinois harvest

| **Composition (%)** | **Plot No. 103** | **Plot No. 208** | **Plot No. 307** | **Plot No. 402** | **Plot No. 501** | **Plot No. 607** |
| --- | --- | --- | --- | --- | --- | --- |
| Extractive  *Hexane*  *Water*  *Ethanol* | 17.23  *4.67*  *9.94*  2.61 | 15.89  *3.70*  *8.78*  *3.41* | 17.93  *4.15*  *8.71*  *5.06* | 15.96  *4.01*  *7.75*  *4.20* | 17.13  *4.08*  *8.38*  *4.69* | 16.25  *4.29*  *7.82*  *4.12* |
| Cellulose | 31.83±1.73 | 35.00±0.48 | 33.33±1.08 | 35.04±0.47 | 33.78±2.16 | 33.49±2.40 |
| Hemicellulose  *Xylan*  *Arabinose*  *Acetic acid* | 20.36±1.85  *15.25±1.44*  *1.88±0.18*  *3.22±0.22* | 22.13±0.67  *16.62±0.57*  *1.99±0.09*  *3.51±0.17* | 21.58±1.42  *16.11±1.6*  *2.02±0.23*  *3.43±0.03* | 22.56±1.05  *16.84±0.89*  *2.21±1.11*  *3.51±0.03* | 20.80±1.34  *15.52±1.05*  *1.96±0.23*  *3.31±0.15* | 21.44±1.57  *15.77±1.43*  *2.37±0.02*  *3.29±0.24* |
| Acid-insoluble lignin | 16.35±0.21 | 16.54±0.65 | 16.34±0.18 | 16.33±0.20 | 16.46±0.49 | 15.59±0.47 |

**Table S1e** Compositional analysis of wild type bagasse samples from Ramada background 2023 Illinois harvest

| **Composition (%)** | **Plot No. 108** | **Plot No. 201** | **Plot No. 303** | **Plot No. 408** | **Plot No. 507** | **Plot No. 601** |
| --- | --- | --- | --- | --- | --- | --- |
| Extractive  *Hexane*  *Water*  *Ethanol* | 15.35  *1.88*  *10.72*  2.74 | 14.33  *1.80*  *9.67*  2.84 | 15.52  *3.25*  *8.46*  *3.80* | 14.17  *2.97*  *8.35*  *2.84* | 13.85  *3.09*  *8.68*  *2.06* | 15.41  *1.74*  *11.28*  *2.39* |
| Cellulose | 41.05±1.30 | 41.64±0.42 | 41.03±0.49 | 42.55±0.70 | 42.00±0.21 | 41.14±0.15 |
| Hemicellulose  *Xylan*  *Arabinose*  *Acetic acid* | 20.03±1.13  *15.79±0.93*  *0.30±0.14*  *3.93±0.11* | 20.94±0.48  *16.76±0.60*  *0.14±0.12*  *4.03±0.01* | 20.72±0.82  *16.45±0.86*  *0.21±0.12*  *4.05±0.13* | 20.85±0.87  *16.50±0.71*  *0.30±0.14*  *4.04±0.01* | 21.55±0.75  *17.23±0.72*  *0.22±0.01*  *4.09±0.02* | 20.09±0.54  *15.95±0.54*  *0.29±0.12*  *3.84±0.16* |
| Acid-insoluble lignin | 15.98±0.51 | 16.59±0.46 | 16.17±0.67 | 16.19±0.68 | 16.69±0.66 | 16.34±0.25 |

**Table S1f** Compositional analysis of RMHO-1 bagasse samples from Ramada background 2023 Illinois harvest

| **Composition (%)** | **Plot No. 106** | **Plot No. 203** | **Plot No. 301** | **Plot No. 407** | **Plot No. 508** | **Plot No. 602** |
| --- | --- | --- | --- | --- | --- | --- |
| Extractive  *Hexane*  *Water*  *Ethanol* | 17.86  *3.91*  *11.51*  2.42 | 16.24  *3.13*  *10.46*  2.65 | 16.68  *3.36*  *10.23*  *3.08* | 17.09  *4.90*  *8.66*  3.52 | 16.52  *4.51*  *9.25*  *2.76* | 14.89  *3.68*  8.60  2.59 |
| Cellulose | 34.58±0.92 | 35.25±0.41 | 36.37±0.47 | 34.60±0.83 | 34.99±0.89 | 34.54±2.41 |
| Hemicellulose  *Xylan*  *Arabinose*  *Acetic acid* | 20.97±0.97  *17.39±1.10*  *ND*  *3.58±0.12* | 21.07±0.63  *17.42±0.77*  *ND*  *3.65±0.13* | 20.86±0.61  *17.21±0.74*  *ND*  *3.65±0.0.13* | 20.16±1.10  *16.57±1.24*  *ND*  *3.59±0.14* | 20.55±1.03  *16.94±1.17*  *ND*  *3.60±0.13* | 18.88±1.92  *16.79±1.79*  *ND*  *2.08±0.21* |
| Acid-insoluble lignin | 14.25±0.69 | 14.27±0.76 | 14.20±0.73 | 13.42±0.09 | 12.69±0.41 | 15.56±0.51 |

**Table S1g** Compositional analysis of RMHO-2 bagasse samples from Ramada background 2023 Illinois harvest

| **Composition (%)** | **Plot No. 107** | **Plot No. 202** | **Plot No. 302** | **Plot No. 406** | **Plot No. 506** | **Plot No. 603** |
| --- | --- | --- | --- | --- | --- | --- |
| Extractive  *Hexane*  *Water*  *Ethanol* | 15.40  *2.50*  *10.68*  *2.21* | 18.89  *3.02*  *13.23*  *2.64* | 16.66  *2.76*  *11.59*  *2.30* | 17.75  *3.43*  *11.89*  *2.42* | 17.03  *3.17*  *11.74*  *2.11* | 15.91  *3.10*  *9.81*  *2.98* |
| Cellulose | 36.42±0.42 | 37.71±0.29 | 38.95±0.35 | 36.21±0.40 | 37.50±1.17 | 37.75±0.75 |
| Hemicellulose  *Xylan*  *Arabinose*  *Acetic acid* | 23.16±0.93  *17.50±1.02*  *1.99±0.07*  *3.66±0.16* | 19.20±0.54  *15.74±0.66*  *ND*  *3.45±0.12* | 19.66±0.83  *16.07±0.94*  *ND*  *3.59±0.12* | 22.23±0.99  *16.78±1.03*  *1.91±0.08*  *3.52±0.12* | 19.59±0.71  *15.79±0.71*  *ND*  *3.79±0.12* | 22.09±1.11  *16.05±1.13*  *1.97±0.09*  *3.62±0.11* |
| Acid-insoluble lignin | 12.70±0.18 | 13.83±0.15 | 13.72±0.308 | 12.58±0.89 | 18.71±9.06 | 12.62±0.66 |

**Table S1h** Compositional analysis of wild type bagasse samples from TX430 background 2024 Illinois harvest

| **Composition (%)** | **Plot No. 6** | **Plot No. 8** | **Plot No. 18** | **Plot No. 21** | **Plot No. 22** | **Plot No. 23** |
| --- | --- | --- | --- | --- | --- | --- |
| Extractive  *Hexane*  *Water*  *Ethanol* | 13.66  *2.16*  *7.59*  *3.90* | 18.26  *2.20*  *12.95*  *3.10* | 16.35  *3.22*  *9.57*  *3.56* | 16.34  *3.07*  *9.00*  *4.35* | 29.98  *2.20*  *24.45*  *3.32* | 14.77  *3.18*  *8.53*  *3.05* |
| Cellulose | 32.50±0.70 | 32.02±0.31 | 31.10±2.09 | 31.20±0.48 | 27.12±0.67 | 30.82±0.86 |
| Hemicellulose  *Xylan*  *Arabinose*  *Acetic acid* | 22.46±1.23  *18.31±1.09*  *ND*  *4.15±0.14* | 21.63±1.17  *17.71±1.00*  *ND*  *3.92±0.16* | 21.11±0.29  *19.32±3.70*  *ND*  *3.93±0.02* | 21.45±0.94  *17.31±0.92*  *ND*  *4.13±0.03* | 18.86±0.71  *15.51±0.61*  *ND*  *3.35±0.12* | 21.18±1.07  *17.22±0.98*  *ND*  *3.95±0.13* |
| Acid-insoluble lignin | 17.54±0.48 | 12.51±0.06 | 16.44±0.13 | 17.42±0.60 | 14.19±0.53 | 17.50±0.17 |

**Table S1i** Compositional analysis of TxHO-1 bagasse samples from TX430 background 2023 Nebraska harvest

| **Composition (%)** | **Plot No. 15** | **Plot No. 20** | **Plot No. 37** | **Plot No. 46** |
| --- | --- | --- | --- | --- |
| Extractive  *Hexane*  *Water*  *Ethanol* | 18.71  *6.93*  *7.98*  *3.78* | 18.34  *3.64*  *8.25*  *3.10* | 19.07  *6.28*  *8.82*  *3.95* | 17.76  *5.79*  *8.5*  *3.46* |
| Cellulose | 28.92±0.74 | 27.96±0.69 | 29.10±0.92 | 29.79±0.14 |
| Hemicellulose  *Xylan*  *Arabinose*  *Acetic acid* | 21.68±1.03  *16.00±0.89*  *2.54±0.12*  *3.14±0.01* | 21.05±0.98  *15.60±0.87*  *2.43±0.12*  *3.02±0.13* | 21.79±1.18  *16.16±0.97*  *2.48±0.20*  *3.14±0.01* | 21.69±0.99  *15.94±0.68*  *2.50±0.20*  *3.24±0.13* |
| Acid-insoluble lignin | 15.73±1.71 | 14.18±2.29 | 14.36±1.19 | 14.94±1.97 |

**Table S1j** Compositional analysis of TxHO-2 bagasse samples from TX430 background 2023 Nebraska harvest

| **Composition (%)** | **Plot No. 3** | **Plot No. 14** | **Plot No. 24** | **Plot No. 28** | **Plot No. 41** | **Plot No. 43** |
| --- | --- | --- | --- | --- | --- | --- |
| Extractive  *Hexane*  *Water*  *Ethanol* | 18.38  *5.94*  *8.59*  3.84 | 21.81  *6.81*  *10.49*  *4.51* | 21.60  *6.76*  *11.05*  *3.77* | 17.69  *5.68*  *8.36*  *3.64* | 17.83  *5.87*  *8.30*  *3.65* | 19.08  *6.62*  *8.88*  *3.57* |
| Cellulose | 33.69±0.69 | 31.11±2.00 | 31.91±0.52 | 32.76±1.17 | 34.06±0.61 | 33.64±0.55 |
| Hemicellulose  *Xylan*  *Arabinose*  *Acetic acid* | 19.94±1.01  *16.12±0.98*  *0.22±0.02*  *3.60±0.01* | 19.26±1.85  *15.49±1.49*  *0.41±0.02*  *3.35±0.31* | 19.61±1.16  *15.67±0.87*  *0.41±0.01*  *3.35±0.11* | 20.23±1.43  *16.16±1.17*  *0.36±0.13*  *3.71±0.14* | 20.54±1.20  *16.34±1.01*  *0.43±0.02*  *3.76±0.12* | 19.85±1.09  *16.25±0.96*  *0.20±0.01*  *3.38±0.12* |
| Acid-insoluble lignin | 13.94±0.66 | 12.57±0.71 | 12.98±0.52 | 18.40±2.03 | 17.70±1.25 | 13.11±0.18 |

**Table S1k** Compositional analysis of TXHO-3 bagasse samples from TX430 background 2023 Nebraska harvest

| **Composition (%)** | **Plot No. 2** | **Plot No. 9** | **Plot No. 12** | **Plot No. 31** | **Plot No. 40** | **Plot No. 47** |
| --- | --- | --- | --- | --- | --- | --- |
| Extractive  *Hexane*  *Water*  *Ethanol* | 16.18  *4.17*  *8.51*  *3.50* | 17.01  *4.74*  *8.14*  *4.13* | 17.07  *4.66*  *7.92*  *4.49* | 17.07  *4.70*  *9.94*  *2.42* | 16.95  *4.97*  *8.27*  *3.70* | 16.37  *3.77*  *9.65*  *2.94* |
| Cellulose | 30.97±0.61 | 30.71±0.41 | 30.54±0.43 | 30.81±0.54 | 31.04±0.79 | 31.26±0.32 |
| Hemicellulose  *Xylan*  *Arabinose*  *Acetic acid* | 20.96±1.14  *17.38±1.015*  *ND*  *3.57±0.13* | 20.81±1.23  *17.25±1.09*  *ND*  *3.56±0.13* | 22.95±1.28  *17.00±1.03*  *2.40±0.10*  *3.54±0.14* | 23.47±1.15  *17.33±1.04*  *2.57±0.20*  *3.56±0.13* | 23.15±0.67  *17.13±0.86*  *2.54±0.01*  *3.46±0.02* | 23.44±1.18  *17.14±0.99*  *2.74±0.30*  *3.55±0.18* |
| Acid-insoluble lignin | 18.17±0.10 | 17.94±0.05 | 18.01±0.38 | 16.79±0.23 | 17.25±0.61 | 16.85±0.16 |

**Table S1l** Compositional analysis of wild type bagasse samples from Ramada background 2023 Nebraska harvest

| **Composition (%)** | **Plot No. 1** | **Plot No. 4** | **Plot No. 11** | **Plot No. 33** | **Plot No. 44** | **Plot No. 48** |
| --- | --- | --- | --- | --- | --- | --- |
| Extractive  *Hexane*  *Water*  *Ethanol* | 16.29  *0.44*  *13.84*  *2.44* | 16.08  *1.05*  *13.00*  *2.02* | 20.32  *1.25*  *17.13*  *1.93* | 13.81  *1.60*  *10.21*  *1.99* | 15.02  *1.52*  *11.24*  *2.25* | 14.94  *1.72*  *11.00*  *2.23* |
| Cellulose | 32.95±0.93 | 37.14±0.25 | 35.70±0.68 | 37.83±0.65 | 35.15±2.11 | 37.09±0.36 |
| Hemicellulose  *Xylan*  *Arabinose*  *Acetic acid* | 19.12±0.40  *15.05±0.31*  *0.22±0.01*  *3.84±0.14* | 22.44±0.72  *18.37±0.81*  *0.22±0.01*  *3.85±0.13* | 21.56±0.50  *17.30±0.49*  *0.41±0.02*  *3.83±0.12* | 24.74±1.18  *18.60±1.04*  *2.05±0.10*  *4.09±0.03* | 23.90±2.15  *17.84±1.74*  *1.94±0.18*  *4.11±0.26* | 23.72±1.24  *17.60±1.03*  *2.24±0.08*  *3.87±0.12* |
| Acid-insoluble lignin | 13.32±0.70 | 13.86±0.81 | 13.58±0.39 | 18.62±0.43 | 19.11±0.59 | 13.68±0.46 |

**Table S1m** Compositional analysis of RMHO-1 bagasse samples from Ramada background 2023 Nebraska harvest

| **Composition (%)** | **Plot No. 5** | **Plot No. 10** | **Plot No. 13** | **Plot No. 32** | **Plot No. 42** | **Plot No. 45** |
| --- | --- | --- | --- | --- | --- | --- |
| Extractive  *Hexane*  *Water*  *Ethanol* | 17.64  *2.35*  *13.07*  *2.21* | 15.91  *2.07*  *10.01*  *3.82* | 18.67  *2.93*  *13.88*  *1.84* | 16.69  *2.61*  *11.12*  *2.95* | 15.65  *1.88*  *11.20*  *2.56* | 18.35  *2.29*  *13.62*  *2.43* |
| Cellulose | 33.96±1.57 | 35.74±2.54 | 31.13±1.38 | 35.41±0.21 | 36.74±0.77 | 35.44±0.81 |
| Hemicellulose  *Xylan*  *Arabinose*  *Acetic acid* | 21.12±0.24  *16.68±0.30*  *0.58±0.14*  *3.85±0.12* | 22.85±2.06  *18.46±1.78*  *0.22±0.01*  *4.16±0.35* | 20.90±0.93  *16.79±0.73*  *0.31±0.14*  *3.79±0.25* | 22.79±0.58  *18.51±0.71*  *ND*  *4.28±0.14* | 22.98±1.41  *18.73±1.26*  *ND*  *4.24±0.15* | 22.14±0.95  *17.92±0.85*  *ND*  *4.22±0.12* |
| Acid-insoluble lignin | 13.98±0.59 | 14.33±0.79 | 13.34±0.36 | 17.56±0.23 | 17.51±0.43 | 18.16±0.21 |

**Table S1n** Compositional analysis of RMHO-2 bagasse samples from Ramada background 2023 Nebraska harvest

| **Composition (%)** | **Plot No. 7** | **Plot No. 16** | **Plot No. 17** | **Plot No. 36** | **Plot No. 38** | **Plot No. 39** |
| --- | --- | --- | --- | --- | --- | --- |
| Extractive  *Hexane*  *Water*  *Ethanol* | 18.02  *3.15*  *13.17*  *1.68* | 16.74  *3.02*  *11.80*  *1.91* | 17.81  *2.78*  *13.08*  *1.93* | 13.19  *2.92*  *8.13*  *2.13* | 13.67  *2.42*  *9.07*  2.17 | 12.78  *1.98*  *8.60*  *2.199* |
| Cellulose | 34.74±0.65 | 36.36±1.23 | 34.60±0.33 | 37.75±0.59 | 38.56±0.28 | 38.90±0.19 |
| Hemicellulose  *Xylan*  *Arabinose*  *Acetic acid* | 21.98±1.05  *18.00±0.95*  *ND*  *3.98±0.12* | 23.20±1.44  *17.32±1.23*  *1.93±0.08*  *3.94±0.12* | 22.20±1.68  *16.72±0.81*  *1.91±0.09*  *3.56±0.01* | 23.27±1.36  *19.10±1.20*  *ND*  *4.17±0.16* | 23.26±0.96  *18.92±0.93*  *ND*  *4.33±0.03* | 23.22±0.91  *19.09±0.89*  *ND*  *4.13±0.01* |
| Acid-insoluble lignin | 13.77±0.18 | 13.26±0.54 | 14.05±0.28 | 14.41±0.31 | 14.46±0.08 | 15.33±0.28 |

**Table S2** Plot-wise lipid data of wild-type and transgenic sorghum genotypes from the TX430 background

| **Illinois 2023 TX430 Wild type** | | | **Nebraska 2023 TX430 Wild type** | | |
| --- | --- | --- | --- | --- | --- |
| **Plot number** | TAG (% wt.) | TFA (% wt.) | **Plot number** | TAG (%wt.) | TFA (% wt.) |
| **104** | 0.63 ± 0.09 | 2.47 ± 0.42 | **6** | 0.10 ± 0.04 | 2.29 ± 0.62 |
| **207** | 0.57 ± 0.11 | 2.37 ± 0.21 | **8** | 0.09 ± 0.08 | 1.83 ± 0.08 |
| **305** | 0.55 ± 0.02 | 2.41 ± 0.18 | **18** | 0.07 ± 0.03 | 2.16 ± 0.10 |
| **403** | 0.53 ± 0.02 | 2.25 ± 0.20 | **21** | 0.08 ± 0.01 | 2.40 ± 0.29 |
| **504** | 0.72 ± 0.09 | 2.38 ± 0.15 | **22** | 0.05 ± 0.01 | 1.89 ± 0.12 |
| **608** | 0.60 ± 0.01 | 2.32 ± 0.14 | **23** | 0.07 ± 0.03 | 2.34 ± 0.43 |
| **Illinois 2023 TxHO-1** | | | **Nebraska 2023 TxHO-1** | | |
| **Plot number** | TAG (%wt.) | TFA (% wt.) | **Plot number** | TAG (%wt.) | TFA (% wt.) |
| **102** | 1.09 ± 0.10 | 4.73 ± 0.45 | **15** | 1.60 ± 0.28 | 7.59 ± 0.39 |
| **205** | 1.10 ± 0.10 | 5.14 ± 0.14 | **20** | 1.47 ± 0.08 | 6.40 ± 0.22 |
| **306** | 1.15 ± 0.07 | 5.18 ± 0.39 | **37** | 1.51 ± 0.20 | 7.57 ± 0.65 |
| **401** | 1.01 ± 0.04 | 4.88 ± 0.43 | **46** | 1.33 ± 0.13 | 6.39 ± 0.74 |
| **Illinois 2023 TxHO-2** | | | **Nebraska 2023 TxHO-2** | | |
| **Plot number** | TAG (%wt.) | TFA (% wt.) | **Plot number** | TAG (%wt.) | TFA (% wt.) |
| **101** | 1.66 ± 0.16 | 6.06 ± 1.20 | **3** | 1.98 ± 0.09 | 6.19 ± 0.98 |
| **206** | 1.57 ± 0.10 | 5.71 ± 1.14 | **14** | **2.26** ± 0.36 | **8.81** ± 1.20 |
| **308** | 1.66 ± 0.14 | 5.73 ± 1.01 | **24** | 1.87 ± 0.14 | 6.20 ± 0.19 |
| **404** | 1.74 ± 0.13 | 6.10 ± 0.62 | **28** | 1.98 ± 0.21 | 6.89 ± 0.87 |
| **502** | 1.66 ± 0.14 | 5.65 ± 1.05 | **41** | 1.98 ± 0.26 | 7.12 ± 0.91 |
| **605** | 2.04 ± 0.33 | 6.93 ± 1.61 | **43** | 2.16 ± 0.17 | 8.06 ± 0.56 |
| **Illinois 2023 TXHO-3** | | | **Nebraska 2023 TXHO-3** | | |
| **Plot number** | TAG (%wt.) | TFA (% wt.) | **Plot number** | TAG (%wt.) | TFA (% wt.) |
| **103** | 1.37 ± 0.03 | 5.09 ± 0.84 | **2** | 0.53 ± 0.08 | 3.52 ± 0.25 |
| **208** | 1.04 ± 0.10 | 4.38 ± 0.07 | **9** | 0.78 ± 0.03 | 4.50 ± 0.40 |
| **307** | 1.10 ± 0.03 | 4.47 ± 0.39 | **12** | 0.61 ± 0.05 | 3.93 ± 0.23 |
| **402** | 0.96 ± 0.06 | 4.55 ± 0.60 | **31** | 0.76 ± 0.05 | 4.66 ± 0.34 |
| **501** | 1.09 ± 0.12 | 5.29 ± 0.56 | **40** | 1.04 ± 0.13 | 5.02 ± 0.76 |
| **607** | 1.09 ± 0.07 | 4.34 ± 0.16 | **47** | 0.62 ± 0.02 | 3.61 ± 0.35 |

**Table S3** Plot-wise lipid data of wild-type and transgenic sorghum bagasse samples from the Ramada background

| **Illinois 2023 Ramada Wild type** | | | **Nebraska 2023 Ramada Wild type** | | |
| --- | --- | --- | --- | --- | --- |
| **Plot number** | TAG (%wt.) | TFA (% wt.) | **Plot number** | TAG (%wt.) | TFA (% wt.) |
| **108** | 0.42 ± 0.04 | 1.45 ± 0.16 | **1** | 0.06 ± 0.05 | 0.58 ± 0.05 |
| **201** | 0.30 ± 0.02 | 1.30 ± 0.10 | **4** | 0.05 ± 0.03 | 0.67 ± 0.05 |
| **303** | 0.34 ± 0.02 | 1.44 ± 0.08 | **11** | 0.06 ± 0.02 | 0.76 ± 0.07 |
| **408** | 0.37 ± 0.05 | 1.38 ± 0.02 | **33** | 0.04 ± 0.02 | 0.55 ± 0.09 |
| **507** | 0.23 ± 0.03 | 1.31 ± 0.13 | **44** | 0.06 ± 0.02 | 0.57 ± 0.07 |
| **601** | 0.32 ± 0.02 | 1.39 ± 0.24 | **48** | 0.07 ± 0.02 | 0.69 ± 0.01 |
| **Illinois 2023 RMHO-1** | | | **Nebraska 2023 RMHO-1** | | |
| **Plot number** | TAG (%wt.) | TFA (% wt.) | **Plot number** | TAG (%wt.) | TFA (% wt.) |
| **106** | 1.35 ± 0.03 | 3.99 ± 0.64 | **5** | 0.69 ± 0.03 | 1.84 ± 0.17 |
| **203** | 0.96 ± 0.07 | 3.14 ± 0.51 | **10** | 0.45 ± 0.02 | 1.44 ± 0.11 |
| **301** | 0.98 ± 0.06 | 3.18 ± 0.34 | **13** | 0.83 ± 0.06 | 2.66 ± 0.76 |
| **407** | 1.32 ± 0.07 | 4.11 ± 0.48 | **32** | 0.69 ± 0.03 | 1.77 ± 0.30 |
| **508** | 1.25 ± 0.15 | 3.71 ± 0.27 | **42** | 0.47 ± 0.04 | 1.27 ± 0.09 |
| **602** | 0.84 ± 0.09 | 2.66 ± 0.29 | **45** | 0.52 ± 0.04 | 1.49 ± 0.13 |
| **Illinois 2023 RMHO-2** | | | **Nebraska 2023 RMHO-2** | | |
| **Plot number** | TAG (%wt.) | TFA (% wt.) | **Plot number** | TAG (%wt.) | TFA (% wt.) |
| **107** | 0.71 ± 0.13 | 2.36 ± 0.35 | **7** | 0.88 ± 0.63 | 2.39 ± 0.06 |
| **202** | 1.07 ± 0.12 | 3.34 ± 0.30 | **16** | 1.07 ± 0.44 | 2.62 ± 0.12 |
| **302** | 1.01 ± 0.25 | 3.50 ± 0.92 | **17** | 0.76 ± 0.38 | 1.92 ± 0.04 |
| **406** | 1.13 ± 0.07 | 3.72 ± 0.70 | **36** | 0.77 ± 0.25 | 1.81 ± 0.02 |
| **506** | 0.99 ± 0.06 | 3.82 ± 1.10 | **38** | 0.45 ± 0.18 | 1.20 ± 0.01 |
| **603** | 1.03 ± 0.11 | 2.92 ± 21 | **39** | 0.59 ± 0.23 | 1.48 ± 0.01 |

**Table S4** Lipid data of wild type and transgenic sorghum genotypes of TX430 and Ramada backgrounds, harvested from Illinois and Nebraska in 2024

| **Illinois 2024** | | | **Nebraska 2024** | |
| --- | --- | --- | --- | --- |
| **Genotype** | TAG (%wt.) | TFA (%wt.) | TAG (%wt.) | TFA (%wt.) |
| **TX-430** | 1.21 ± 0.05 | 2.28 ± 0.05 | 0.03 ± 0.06 | 0.85 ± 0.06 |
| **TxHO-1** | 0.98 ± 0.01 | 2.13 ± 0.09 | 0.48 ± 0.08 | 1.67 ± 0.02 |
| **TxHO-2** | 1.31 ± 0.02 | 2.90 ± 0.09 | 0.87 ± 0.14 | 2.50 ± 0.07 |
| **TXHO-3** | 1.13 ± 0.02 | 2.82 ± 0.11 | 0.23 ± 0.08 | 0.96 ± 0.01 |
| **Ramada** | 0.32 ± 0.01 | 0.78 ± 0.06 |  |  |
| **RMHO-1** | 0.48 ± 0.04 | 1.13 ± 0.09 |  |  |
| **RMHO-2** | 0.74 ± 0.02 | 1.49 ± 0.07 |  |  |

**Table S5** Composition of phenolic compounds in fermentation broth of Ramada background samples from the 2023 harvest

| **Sweet sorghum background** | **Wild type** | | **Transgenic** | |
| --- | --- | --- | --- | --- |
| **Phenolics (relative concentration)** | **Illinois** | **Nebraska** | **Illinois** | **Nebraska** |
| (2R)-2-(4-Hydroxyphenyl) propanoic acid | 3.5 | 1.3 | ND | ND |
| 1-O-trans-p-Coumaroylglycerol | 179.7 | 25.2 | 131.1 | 18.2 |
| 2-(4-Hydroxy-3-methoxyphenyl) ethanol | 1.3 | 1.5 | ND | 1.2 |
| 2-(4-hydroxyphenyl)-2-oxoacetic acid | 39.4 | 40.5 | 20.1 | 24.4 |
| 2-(4-hydroxyphenyl) ethanol | 106.6 | 171.3 | 75.2 | 115.0 |
| 2,3-dihydroxybenzoic acid | 7.3 | 6.5 | 12.7 | 5.9 |
| 3-(4-Hydroxyphenyl)-1-propanol | 24.4 | 46.5 | 27.5 | 35.2 |
| 3-(Hydroxymethyl) benzene-1,2-diol | 14.2 | 13.5 | 14.6 | 12.1 |
| 3,4-Dihydroxyphenylacetic Acid | 4.8 | 6.3 | 4.5 | 5.4 |
| 3-Hydroxy-4-methoxybenzaldehyde | 10.7 | 12.6 | 9.4 | 8.0 |
| 3-Hydroxy-4-methoxybenzyl alcohol | 682.8 | 544.8 | 1051.0 | 436.1 |
| 3-hydroxyphenylacetic acid | ND | ND | ND | ND |
| 3-Methylcatechol | 10.4 | 8.2 | 17.1 | 4.4 |
| 3-Vanilpropanol | 633.0 | 1032.3 | 697.9 | 789.5 |
| 4-Hydroxy-3-methoxyphenethylene glycol | ND | ND | 26.4 | 7.0 |
| 4-hydroxybenzaldehyde | 6.5 | 5.7 | 5.8 | 4.8 |
| 4-Hydroxycinnamic acid | 34.7 | 128.9 | ND | ND |
| 4-Vinylphenol | 179.8 | 162.0 | 177.5 | 119.0 |
| Acetosyringone | 7.5 | 7.2 | 4.8 | 4.3 |
| Acetovanillone | 8.6 | 7.6 | ND | 5.6 |
| benzene-1,2,4-triol | ND | ND | ND | ND |
| Benzeneacetic acid | 16.4 | 25.5 | 27.4 | 17.2 |
| Benzenepropanoic acid, a-hydroxy | 12.4 | 38.6 | 28.0 | 21.9 |
| BENZOIC ACID | 520.8 | 669.7 | 1150.1 | 449.6 |
| Benzoic acid, 2,3-dihydroxy | ND | 59.1 | ND | 1.5 |
| Benzoic acid, 2,5-dihydroxy | 23.8 | 30.1 | 20.2 | 42.1 |
| Benzoic acid, 2-hydroxy | 308.7 | 164.0 | 706.6 | 184.2 |
| Benzoic acid, 3-hydroxy | 5.8 | 4.7 | 9.7 | 3.1 |
| Benzoic acid, 4-ethoxy- | 15.5 | 13.7 | ND | 19.9 |
| Benzoic acid, 4-hydroxy | 498.4 | 1354.5 | 463.1 | 697.7 |
| CAFFEIC acid | 15.1 | 15.9 | 15.6 | 10.9 |
| Coniferryl alchool | 19.8 | 39.2 | 14.8 | 33.1 |
| Coniferyl alcohol | ND | ND | 12.1 | ND |
| ferulic acid | 784.6 | 571.7 | 639.8 | 468.1 |
| Homovanillic Acid | 17.7 | 6.4 | 34.7 | 14.0 |
| Hydrocaffeic acid | 14.1 | 4.1 | 9.5 | 3.3 |
| HYDROQUINONE | 12.3 | ND | 54.9 | ND |
| Medioresinol | 4.2 | 5.4 | 7.3 | 1.9 |
| O-acetylsalicylic acid | ND | 6.2 | ND | 4.6 |
| p-coumaric acid | 4072.4 | 5733.6 | 4079.4 | 4545.3 |
| Phenylacetic acid, 3-methoxy-4-hydroxy | ND | ND | ND | ND |
| Phenylpyruvic acid | ND | 5.7 | ND | 2.5 |
| p-hydroxyacetophenone | 20.9 | ND | ND | ND |
| P-HYDROXYBENZYL ALCOHOL | 1054.9 | 1183.8 | 1098.6 | 778.3 |
| p-hydroxyhydrocinnamic acid | 8.2 | 12.7 | ND | ND |
| p-Hydroxyphenylacetic acid | 227.2 | 293.0 | 37.1 | 238.0 |
| Protocatechuic acid | 52.6 | 76.6 | 45.4 | 61.0 |
| Sinapic acid | ND | 3.2 | ND | 2.3 |
| Sinapyl alcohol | 10.6 | 12.6 | ND | 13.0 |
| stearic acid | ND | ND | ND | 17.4 |
| Syringaldehyde | 4.9 | 7.6 | ND | 3.4 |
| Syringaresinol | 34.8 | 38.3 | 28.1 | 25.5 |
| syringic acid | 118.2 | 144.6 | 98.9 | 120.3 |
| Syringol | 7.4 | 5.7 | 7.6 | 3.9 |
| vanillic acid | 163.3 | 287.9 | 108.8 | 22.9 |

**Table S6** Composition of phenolic compounds in fermentation broth of TX430 background samples from the 2023 harvest

| **Grain background** | **Illinois** | | **Nebraska** | |
| --- | --- | --- | --- | --- |
| **Phenolics (relative concentration)** | **Wild type** | **Transgenic** | **Wild type** | **Transgenic** |
| (2R)-2-(4-Hydroxyphenyl) propanoic acid | 2.3 | 6.1 | 4.7 | 3.6 |
| 1-O-trans-p-Coumaroylglycerol | 510.3 | 549.6 | 44.8 | 54.9 |
| 2-(4-Hydroxy-3-methoxyphenyl) ethanol | 2.0 | 1.5 | 1.5 | 1.8 |
| 2-(4-hydroxyphenyl)-2-oxoacetic acid | 32.4 | 22.2 | 29.3 | 30.4 |
| 2-(4-hydroxyphenyl) ethanol | 172.1 | 313.2 | 115.4 | 150.6 |
| 2,3-dihydroxybenzoic acid | 10.6 | 6.7 | 6.5 | 7.7 |
| 3-(4-Hydroxyphenyl)-1-propanol | 25.0 | 28.5 | 18.7 | 23.1 |
| 3-(Hydroxymethyl) benzene-1,2-diol | 11.0 | 21.2 | 3.3 | 7.2 |
| 3,4-Dihydroxyphenylacetic Acid | 5.4 | 5.1 | 5.1 | 8.1 |
| 3-Hydroxy-4-methoxybenzaldehyde | 8.6 | 9.8 | 6.7 | ND |
| 3-Hydroxy-4-methoxybenzyl alcohol | 681.6 | 720.6 | 642.7 | 735.2 |
| 3-hydroxyphenylacetic acid | ND | ND | ND | ND |
| 3-Methylcatechol | 3.7 | 5.1 | ND | ND |
| 3-Vanilpropanol | 620.5 | 593.0 | 606.7 | 709.3 |
| 4-Hydroxy-3-methoxyphenethylene glycol | ND | ND | ND | ND |
| 4-hydroxybenzaldehyde | 4.5 | 6.4 | 4.8 | 5.2 |
| 4-Hydroxycinnamic acid | ND | 57.9 | 58.0 | 69.6 |
| 4-Vinylphenol | 118.0 | 152.1 | 142.4 | 147.3 |
| Acetosyringone | 4.4 | 7.1 | 2.5 | ND |
| Acetovanillone | 10.8 | 12.1 | 8.8 | 9.9 |
| benzene-1,2,4-triol | ND | ND | ND | ND |
| Benzeneacetic acid | 10.8 | 32.1 | 16.4 | 18.4 |
| Benzenepropanoic acid, a-hydroxy | 15.0 | 20.9 | 100.2 | 109.9 |
| BENZOIC ACID | 587.3 | 660.1 | 578.6 | 599.8 |
| Benzoic acid, 2,3-dihydroxy | 48.9 | ND | ND | ND |
| Benzoic acid, 2,5-dihydroxy | 27.3 | 58.6 | 39.2 | 42.1 |
| Benzoic acid, 2-hydroxy | 293.9 | 297.5 | 314.1 | 412.9 |
| Benzoic acid, 3-hydroxy | 4.1 | 3.3 | 5.6 | 6.4 |
| Benzoic acid, 4-ethoxy- | 25.8 | 36.2 | 12.6 | 23.4 |
| Benzoic acid, 4-hydroxy | 684.6 | 876.1 | 753.9 | 782.9 |
| CAFFEIC acid | 12.4 | 10.4 | 12.6 | 13.8 |
| Coniferryl alchool | 16.6 | 18.5 | 11.5 | 13.8 |
| Coniferyl alcohol | ND | ND | ND | ND |
| ferulic acid | 6.6 | 599.6 | 8.1 | 8.6 |
| Homovanillic Acid | 23.8 | 23.2 | 21.5 | 24.7 |
| Hydrocaffeic acid | 9.0 | 13.5 | 8.3 | 5.2 |
| HYDROQUINONE | 10.2 | 40.7 | ND | ND |
| Medioresinol | ND | 0.2 | 0.3 | 2.2 |
| O-acetylsalicylic acid | ND | ND | ND | ND |
| p-coumaric acid | 4080.2 | 3885.6 | 3295.8 | 3667.2 |
| Phenylacetic acid, 3-methoxy-4-hydroxy | ND | ND | ND | ND |
| Phenylpyruvic acid | ND | ND | 4.1 | 3.3 |
| p-hydroxyacetophenone | ND | ND | ND | ND |
| P-HYDROXYBENZYL ALCOHOL | 581.8 | 578.3 | 796.8 | 856.1 |
| p-hydroxyhydrocinnamic acid | 13.7 | 14.7 | 10.0 | 13.8 |
| p-Hydroxyphenylacetic acid | 110.3 | 190.3 | 179.4 | 198.5 |
| Protocatechuic acid | 64.8 | 62.4 | 65.3 | 73.8 |
| Sinapic acid | 1.0 | 1.1 | 0.9 | 1.0 |
| Sinapyl alcohol | ND | 5.9 | ND | ND |
| stearic acid | 22.5 | ND | ND | ND |
| Syringaldehyde | 2.4 | ND | 2.7 | 3.1 |
| Syringaresinol | 5.6 | 1.5 | 3.9 | 2.1 |
| syringic acid | 61.9 | 55.8 | 66.8 | 112.2 |
| Syringol | 4.2 | 4.5 | 4.5 | 5.0 |
| vanillic acid | 231.0 | 384.0 | 215.7 | 234.5 |

**Table S7** Composition of phenolic compounds in fermentation broth of TX430 background samples from the 2024 harvest

| **Grain background** | **Wild type** | | **Transgenic** | |
| --- | --- | --- | --- | --- |
| **Phenolics (relative concentration)** | **Illinois** | **Nebraska** | **Illinois** | **Nebraska** |
| (2R)-2-(4-Hydroxyphenyl) propanoic acid | 2.9 | 16.4 | 1.6 | 7.4 |
| 1-O-trans-p-Coumaroylglycerol | 371.2 | 55.3 | 486.5 | 47.1 |
| 2-(4-Hydroxy-3-methoxyphenyl) ethanol | 0.8 | 1.1 | 1.0 | 0.7 |
| 2-(4-hydroxyphenyl)-2-oxoacetic acid | 10.2 | 8.9 | 18.9 | 35.7 |
| 2-(4-hydroxyphenyl) ethanol | 114.7 | 6.1 | 129.6 | 6.7 |
| 2,3-dihydroxybenzoic acid | 13.8 | 48.2 | 9.1 | 81.4 |
| 3-(4-Hydroxyphenyl)-1-propanol | 11.8 | ND | 20.2 | ND |
| 3-(Hydroxymethyl) benzene-1,2-diol | ND | ND | 13.0 | ND |
| 3,4-Dihydroxyphenylacetic Acid | ND | 10.0 | 1.6 | 8.7 |
| 3-Hydroxy-4-methoxybenzaldehyde | 10.6 | 466.8 | 5.5 | 375.2 |
| 3-Hydroxy-4-methoxybenzyl alcohol | 602.7 | 4.9 | ND | 14.7 |
| 3-hydroxyphenylacetic acid | 27.0 | ND | ND | 91.0 |
| 3-Methylcatechol | ND | 14.8 | 3.2 | 11.1 |
| 3-Vanilpropanol | 402.3 | ND | 565.8 | ND |
| 4-Hydroxy-3-methoxyphenethylene glycol | ND | ND | ND | ND |
| 4-hydroxybenzaldehyde | 4.6 | 458.7 | 3.3 | 389.8 |
| 4-Hydroxycinnamic acid | ND | ND | ND | 42.0 |
| 4-Vinylphenol | 59.5 | 210.7 | 122.8 | 158.2 |
| Acetosyringone | 2.5 | 14.0 | ND | 7.6 |
| Acetovanillone | 8.9 | 11.7 | 10.0 | 20.6 |
| benzene-1,2,4-triol | ND | ND | ND | ND |
| Benzeneacetic acid | 40.8 | 7.5 | 22.0 | 8.4 |
| Benzenepropanoic acid, a-hydroxy | 12.8 | ND | 9.9 | ND |
| BENZOIC ACID | 527.3 | 529.8 | 501.9 | 484.7 |
| Benzoic acid, 2,3-dihydroxy | ND | 55.4 | ND | ND |
| Benzoic acid, 2,5-dihydroxy | 24.0 | 2.1 | 38.2 | 124.7 |
| Benzoic acid, 2-hydroxy | 99.2 | 695.4 | 81.3 | 13.1 |
| Benzoic acid, 3-hydroxy | 6.0 | 18.2 | 2.4 | 11.4 |
| Benzoic acid, 4-ethoxy- | 18.7 | 21.9 | ND | 9.4 |
| Benzoic acid, 4-hydroxy | 678.1 | 322.3 | 656.3 | 477.7 |
| CAFFEIC acid | 2.4 | 14.9 | 7.4 | 10.3 |
| Coniferryl alchool | 9.7 | 12.0 | 9.0 | 10.4 |
| Coniferyl alcohol | ND | ND | ND | ND |
| ferulic acid | 545.1 | 633.4 | 410.8 | 516.8 |
| Homovanillic Acid | 21.5 | 22.2 | 17.3 | 17.2 |
| Hydrocaffeic acid | ND | 44.3 | 4.5 | 41.7 |
| HYDROQUINONE | ND | 16.3 | 4.6 | 17.6 |
| Medioresinol | ND | 0.3 | ND | ND |
| O-acetylsalicylic acid | ND | ND | 3.1 | ND |
| p-coumaric acid | 3905.8 | 3703.3 | 3102.4 | 29.3 |
| Phenylacetic acid, 3-methoxy-4-hydroxy | 21.5 | 30.7 | ND | ND |
| Phenylpyruvic acid | ND | ND | ND | ND |
| p-hydroxyacetophenone | 37.1 | 23.4 | 35.1 | 54.0 |
| P-HYDROXYBENZYL ALCOHOL | 474.2 | 11.4 | 405.9 | 15.6 |
| p-hydroxyhydrocinnamic acid | 23.8 | 24.3 | 12.2 | 15.9 |
| p-Hydroxyphenylacetic acid | 91.0 | 352.8 | 97.2 | 344.4 |
| Protocatechuic acid | 88.8 | 139.3 | 129.6 | 268.0 |
| Sinapic acid | ND | 0.6 | 1.0 | ND |
| Sinapyl alcohol | ND | ND | ND | ND |
| stearic acid | ND | 16.1 | ND | ND |
| Syringaldehyde | 3.6 | 82.7 | ND | 72.7 |
| Syringaresinol | 3.1 | 5.0 | 2.2 | 1.2 |
| syringic acid | 102.3 | 90.8 | 66.4 | 107.9 |
| Syringol | 3.7 | 8.8 | 3.5 | 8.5 |
| vanillic acid | 232.3 | 171.2 | 207.2 | 194.9 |

**Table S8** Composition of phenolic compounds in fermentation broth of Ramada background samples from the 2024 harvest

| **Sweet sorghum background** | **Illinois** | |
| --- | --- | --- |
| **Phenolics (relative concentration)** | **Wild type** | **Transgenic** |
| (2R)-2-(4-Hydroxyphenyl) propanoic acid | 2.0 | 1.2 |
| 1-O-trans-p-Coumaroylglycerol | 47.3 | 63.6 |
| 2-(4-Hydroxy-3-methoxyphenyl) ethanol | 0.8 | ND |
| 2-(4-hydroxyphenyl)-2-oxoacetic acid | 22.7 | 28.1 |
| 2-(4-hydroxyphenyl) ethanol | 89.1 | 62.3 |
| 2,3-dihydroxybenzoic acid | 10.3 | 4.8 |
| 3-(4-Hydroxyphenyl)-1-propanol | 14.2 | 24.4 |
| 3-(Hydroxymethyl) benzene-1,2-diol | 1.4 | 3.4 |
| 3,4-Dihydroxyphenylacetic Acid | 0.8 | 2.4 |
| 3-Hydroxy-4-methoxybenzaldehyde | 12.9 | 6.2 |
| 3-Hydroxy-4-methoxybenzyl alcohol | 525.0 | 563.1 |
| 3-hydroxyphenylacetic acid | ND | ND |
| 3-Methylcatechol | ND | 4.8 |
| 3-Vanilpropanol | 507.5 | 662.3 |
| 4-Hydroxy-3-methoxyphenethylene glycol | 3.8 | ND |
| 4-hydroxybenzaldehyde | 6.3 | 7.6 |
| 4-Hydroxycinnamic acid | ND | 62.7 |
| 4-Vinylphenol | 65.6 | 127.7 |
| Acetosyringone | 4.4 | 5.5 |
| Acetovanillone | 4.9 | 5.1 |
| benzene-1,2,4-triol | ND | ND |
| Benzeneacetic acid | 31.5 | 18.1 |
| Benzenepropanoic acid, a-hydroxy | 11.5 | 9.3 |
| BENZOIC ACID | 523.6 | 440.7 |
| Benzoic acid, 2,3-dihydroxy | ND | ND |
| Benzoic acid, 2,5-dihydroxy | 8.5 | 51.1 |
| Benzoic acid, 2-hydroxy | 57.7 | 201.0 |
| Benzoic acid, 3-hydroxy | 5.7 | 4.3 |
| Benzoic acid, 4-ethoxy- | 13.2 | 16.1 |
| Benzoic acid, 4-hydroxy | 367.9 | 353.9 |
| CAFFEIC acid | 7.1 | 9.2 |
| Coniferyl alcohol | 22.4 | 32.8 |
| Coniferyl alcohol | ND | ND |
| ferulic acid | 545.3 | 443.6 |
| Homovanillic Acid | 18.0 | 13.1 |
| Hydrocaffeic acid | ND | 2.4 |
| HYDROQUINONE | ND | 8.3 |
| Medioresinol | 1.5 | 3.3 |
| O-acetylsalicylic acid | ND | ND |
| p-coumaric acid | 4835.7 | 4098.4 |
| Phenylacetic acid, 3-methoxy-4-hydroxy | ND | ND |
| Phenylpyruvic acid | 2.6 | 3.6 |
| p-hydroxyacetophenone | 19.0 | 13.4 |
| P-HYDROXYBENZYL ALCOHOL | 863.8 | 1047.5 |
| p-hydroxyhydrocinnamic acid | 6.5 | ND |
| p-Hydroxyphenylacetic acid | 173.2 | 129.6 |
| Protocatechuic acid | 42.1 | 42.1 |
| Sinapic acid | ND | ND |
| Sinapyl alcohol | ND | 13.7 |
| stearic acid | ND | ND |
| Syringaldehyde | 5.2 | 3.7 |
| Syringaresinol | 33.8 | 36.1 |
| syringic acid | 120.0 | 107.2 |
| Syringol | 4.5 | 6.3 |
| vanillic acid | 150.5 | 153.1 |

**Table S9** Bioethanol and TFA yields from sorghum genotypes on a fresh weight basis

| **Genotype** | **Crop yield (tons/ha)** | **TFA (Kg/ha)** | **Ethanol (kg/ha)** |
| --- | --- | --- | --- |
| **2023 Illinois harvest grain background** | | | |
| **TX430 wild type** | 30.3 | 214.3 | 1613.5 |
| **TxHO-2** | 27.1 | 488.5 | 1238.1 |
| **2023 Nebraska harvest grain background** | | | |
| **TX430 wild type** | 43.6 | 265.3 | 1952.8 |
| **TxHO-2** | 37.6 | 652.7 | 1174.5 |
| **2023 Illinois harvest sweet background** | | | |
| **Ramada wild type** | 52.3 | 244.1 | 3755.3 |
| **RMHO-1** | 40.6 | 449.4 | 2467.3 |
| **2023 Nebraska harvest sweet background** | | | |
| **Ramada wild type** | 49.3 | 64.2 | 1854.1 |
| **RMHO-1** | 49.2 | 240.6 | 2004.1 |
| **2024 Illinois harvest grain background** | | | |
| **TX430 wild type** | 23.2 | 104.1 | 775.8 |
| **TxHO-2** | 21.2 | 127.7 | 829.01 |
| **2024 Nebraska harvest grain background** | | | |
| **TX 430 wild type** | 21.04 | 39.3 | 867.5 |
| **TxHO-2** | 20.5 | 99.2 | 633.4 |
| **2024 Illinois harvest sweet background** | | | |
| **Ramada wild type** | 55.1 | 97.41 | 2851.3 |
| **RMHO-1** | 48.5 | 150.2 | 2184.1 |

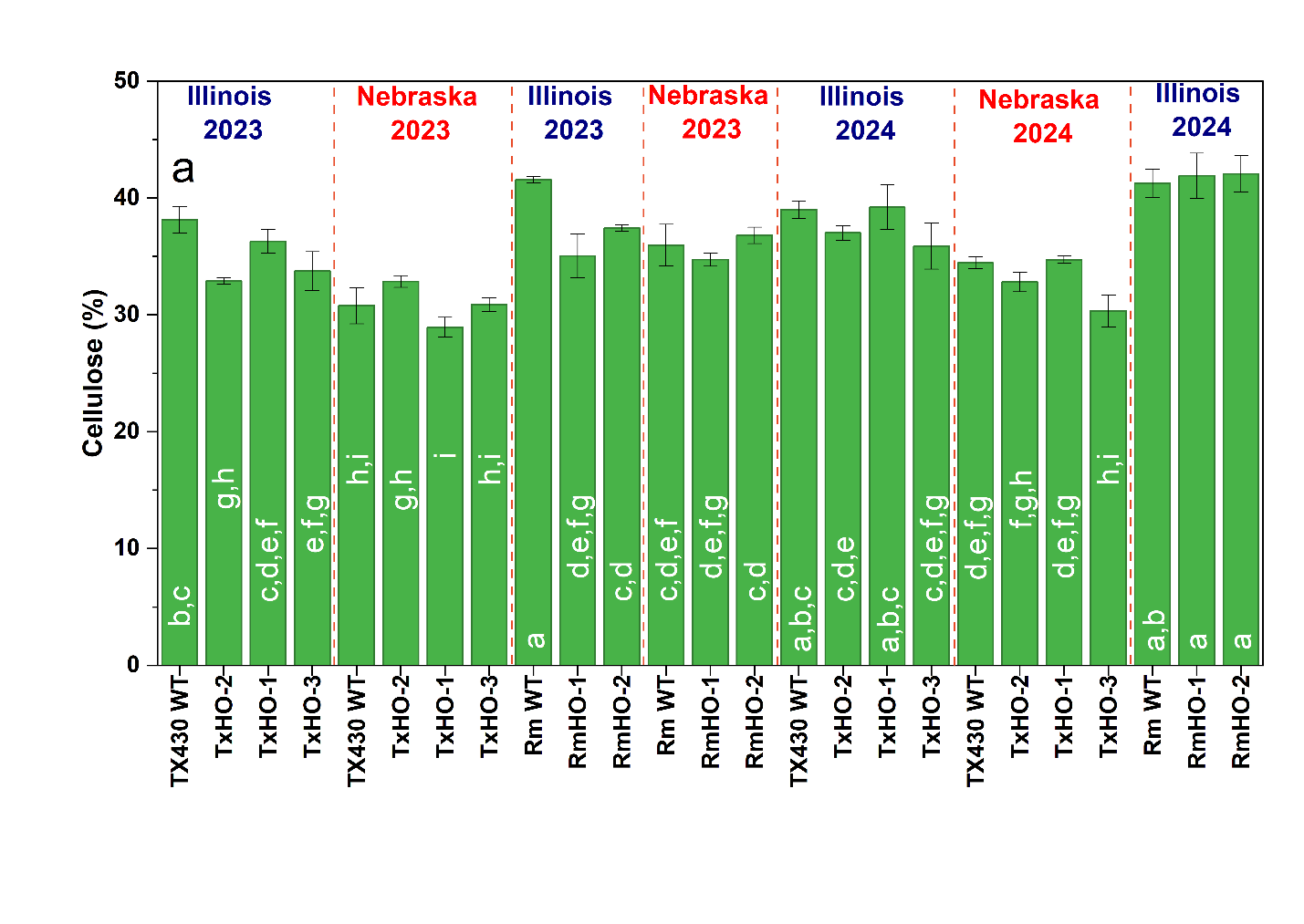

**Fig. S1a** Cellulose content of raw bagasse samples across all genotypes, harvest years, and locations, statistically analyzed to identify the similarities between the samples. Bars that do not share a letter are significantly different.

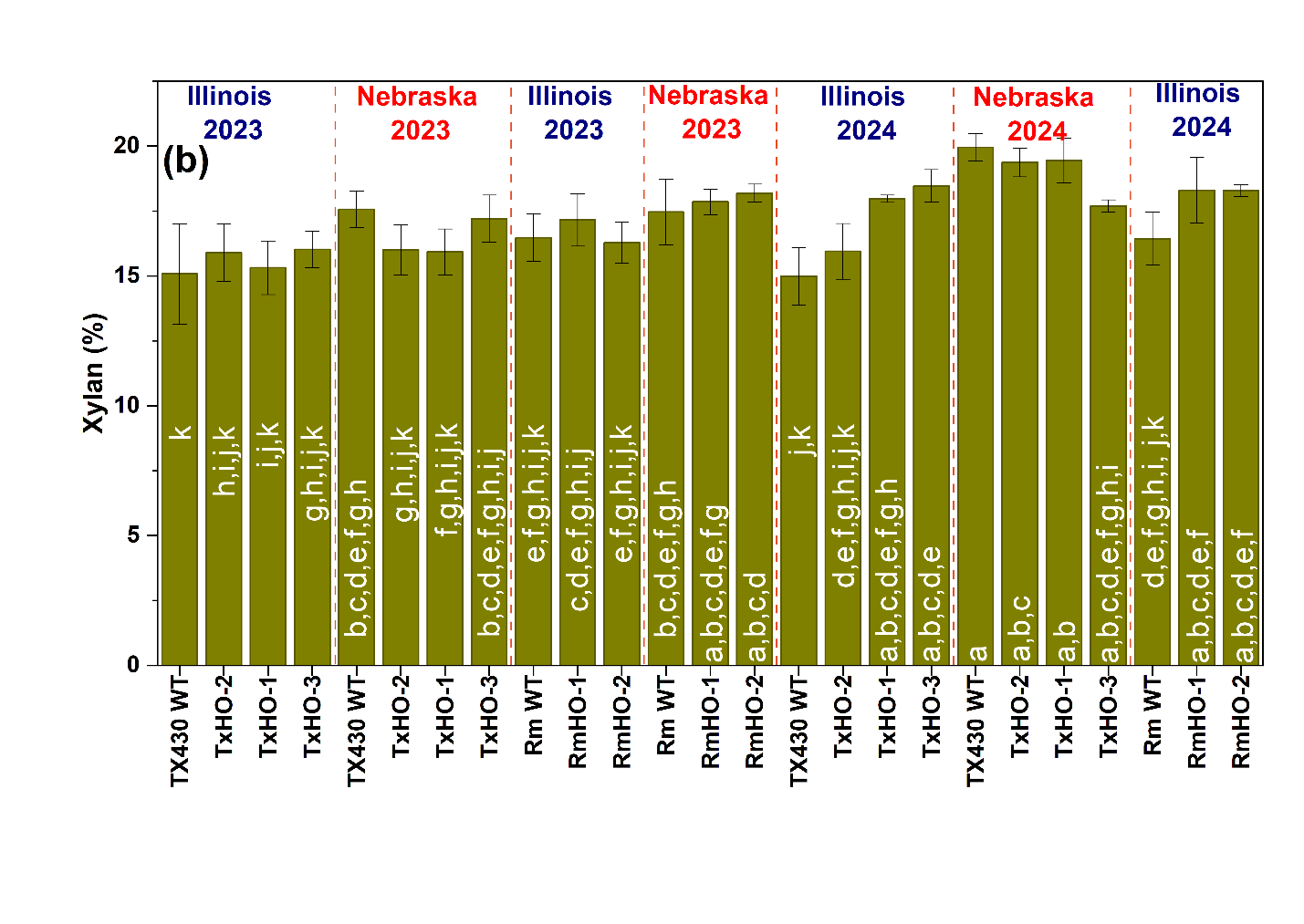

**Fig. S1b** Xylan content of raw bagasse samples across all genotypes, harvest years, and locations, statistically analyzed to identify the similarities between the samples. Bars that do not share a letter are significantly different.

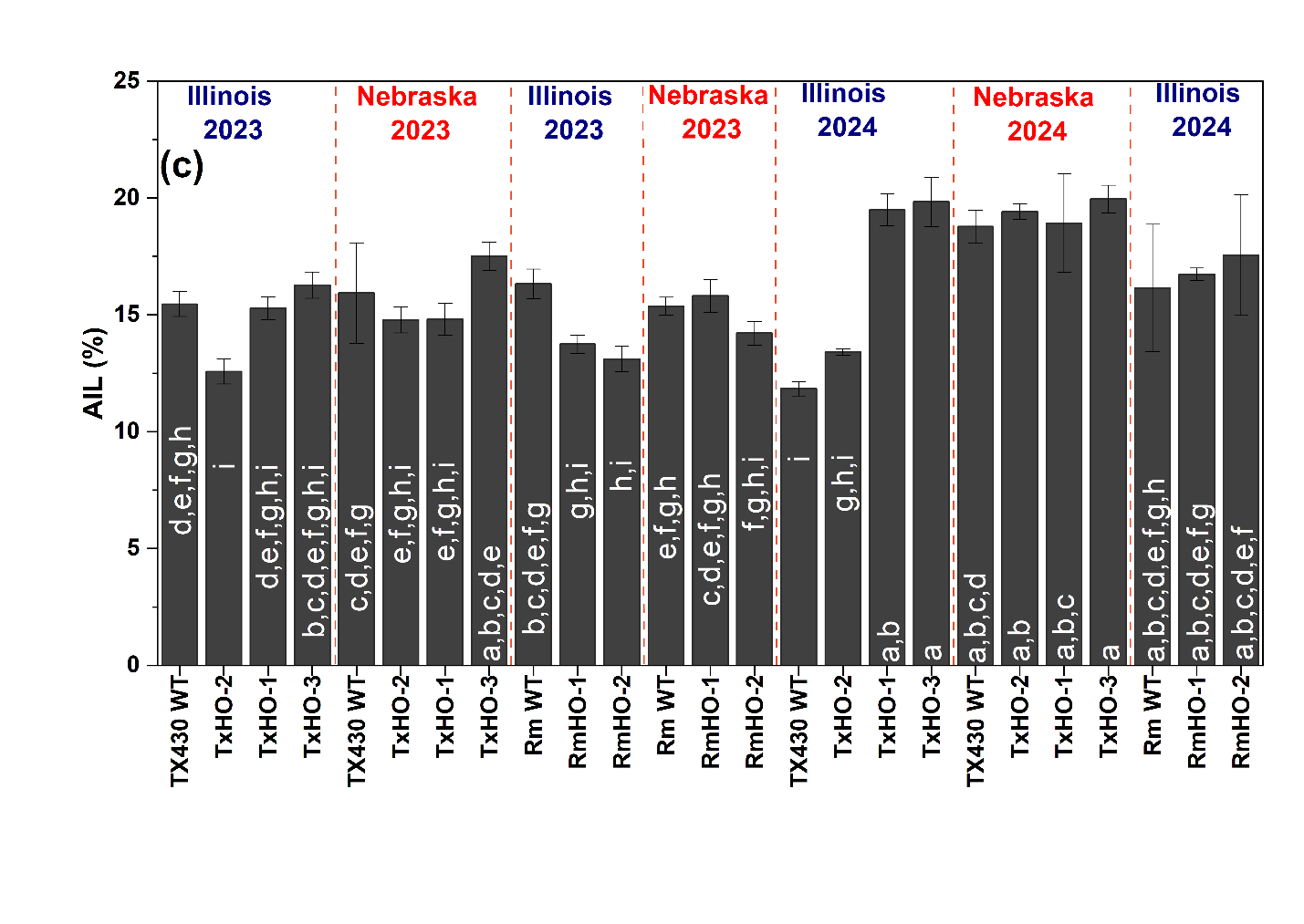

**Fig. S1c** Acid-insoluble lignin content of raw bagasse samples across all genotypes, harvest years, and locations, statistically analyzed to identify the similarities between the samples. Bars that do not share a letter are significantly different.

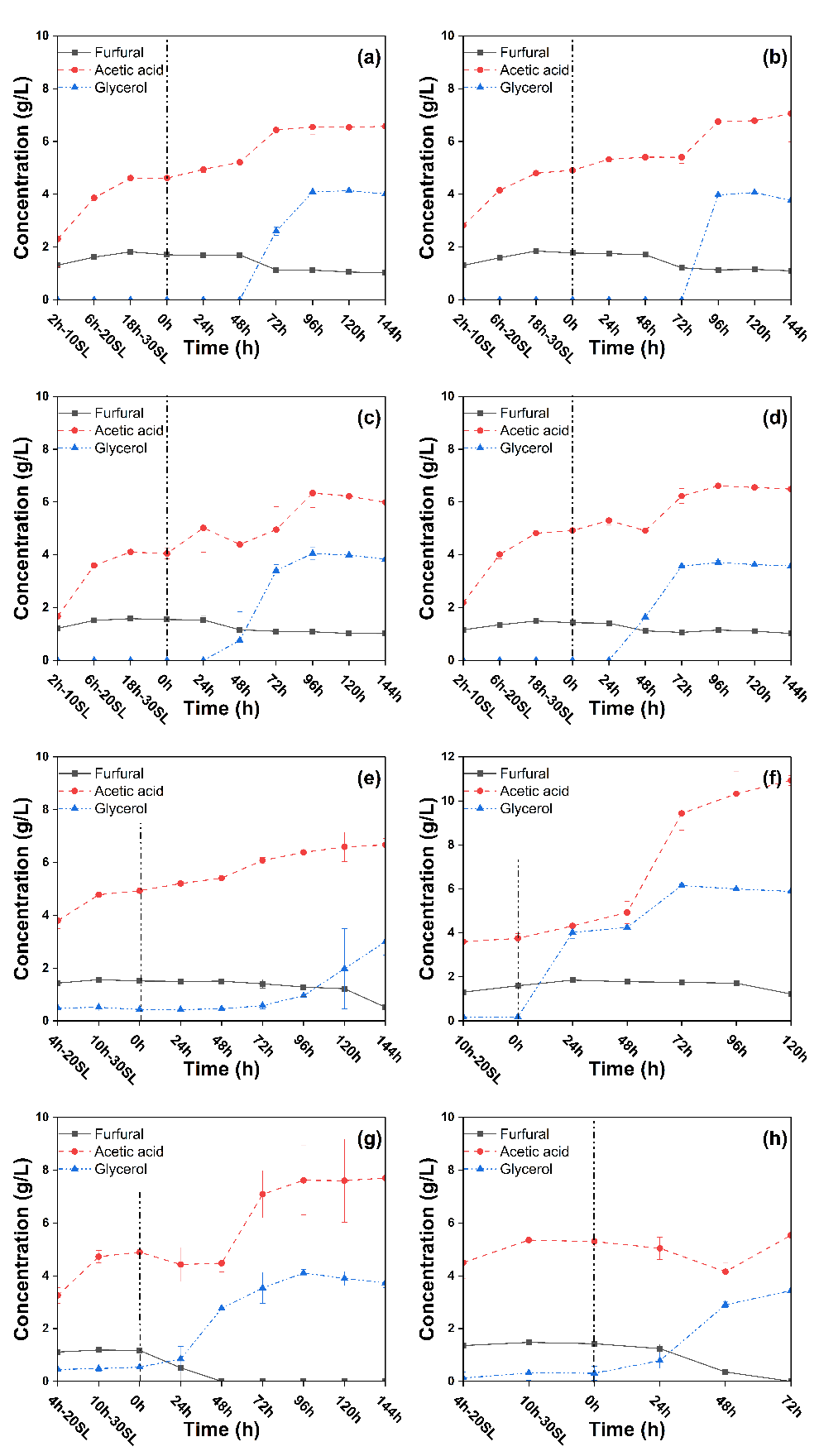

**Fig. S2** Furfural, acetic acid, and glycerol kinetics over the course of the semi-integrated bioprocess of selected wild-type and transgenic samples from the Ramada background from Illinois and Nebraska harvests in 2023 and 2024.

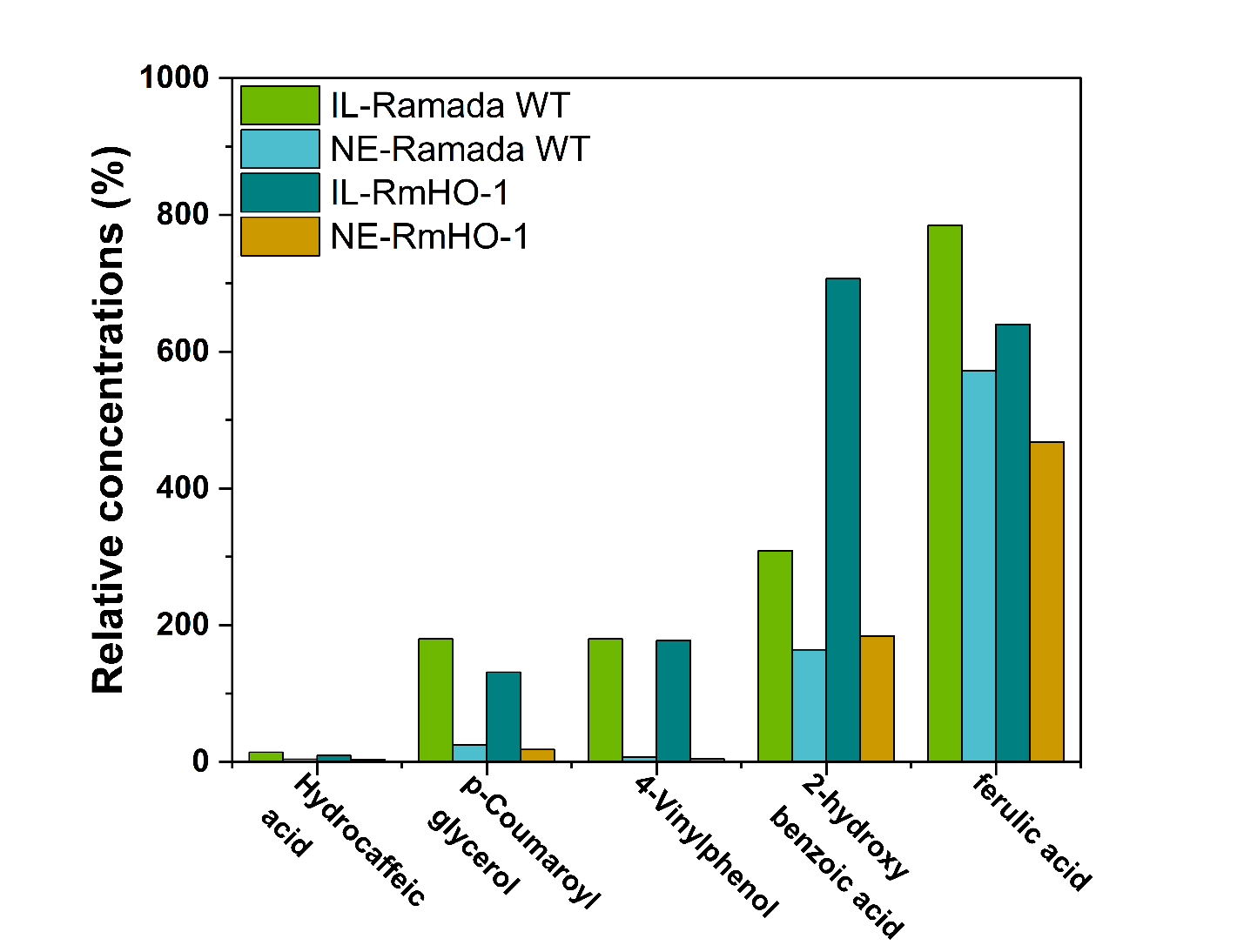

**Fig. S3** Higher phenolic compounds in the Illinois 2023 harvest of wild-type and transgenic sorghum from the Ramada background, corresponding to Nebraska samples.

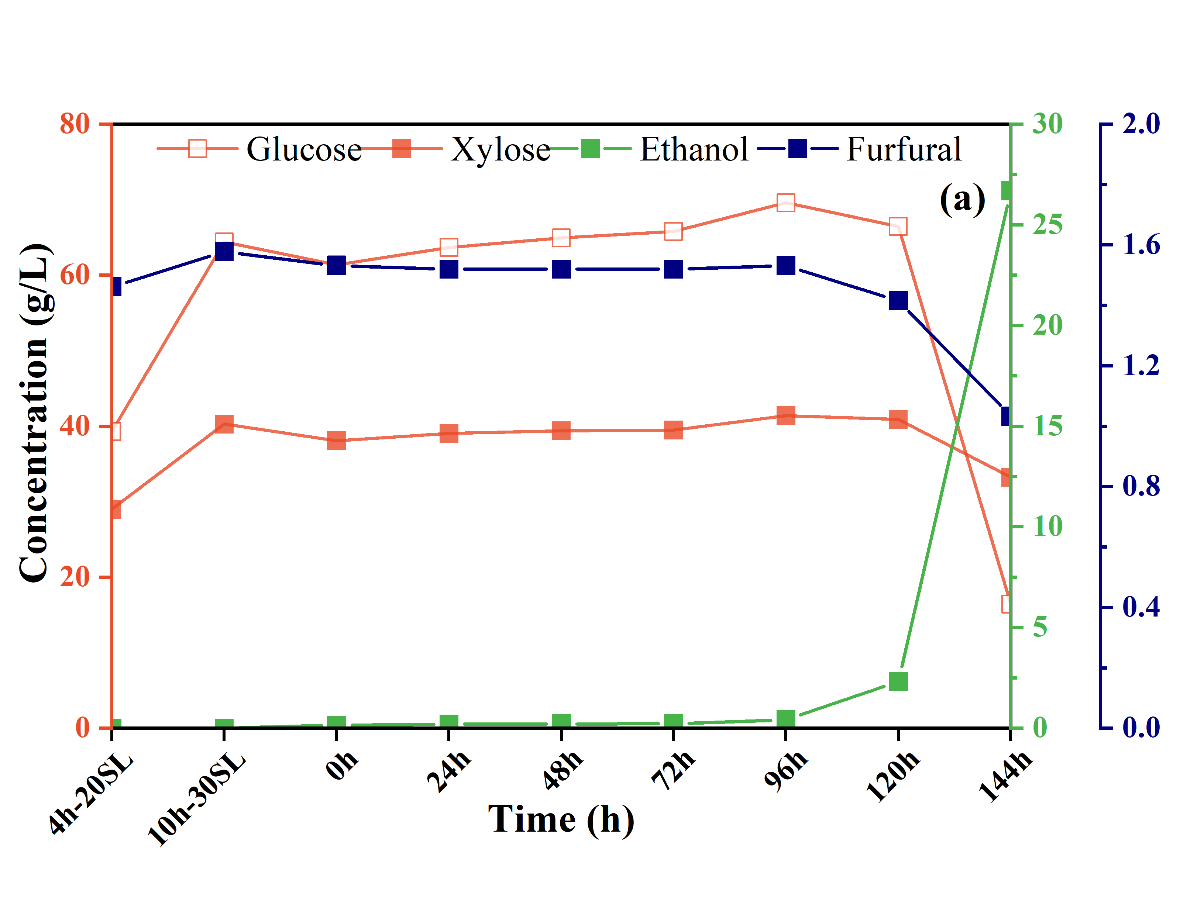

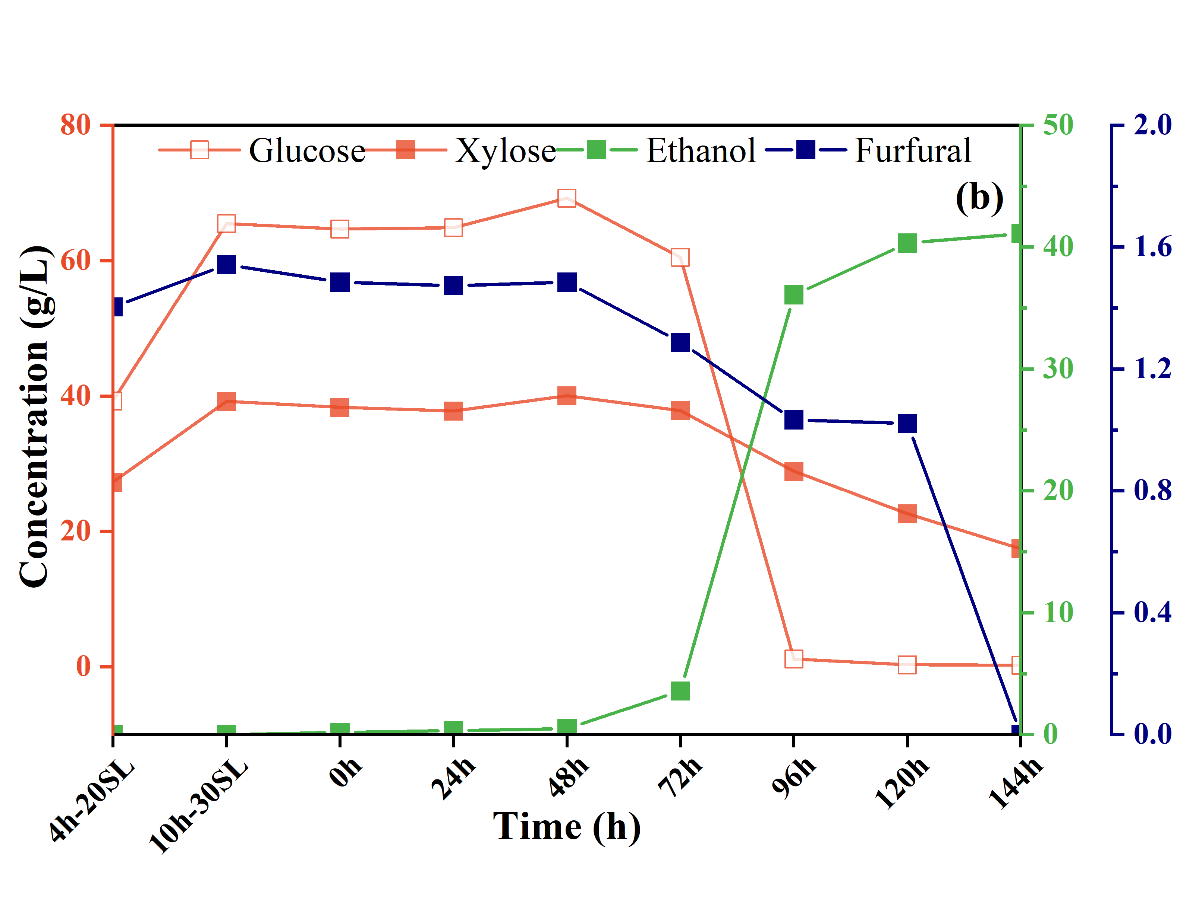

**Fig. S4** Semi-integrated bioprocess of wild-type Ramada sorghum from the 2024 Illinois harvest indicates furfural consumption influences fermentation efficiency of a) Replicate-1 and b) Replicate-2.

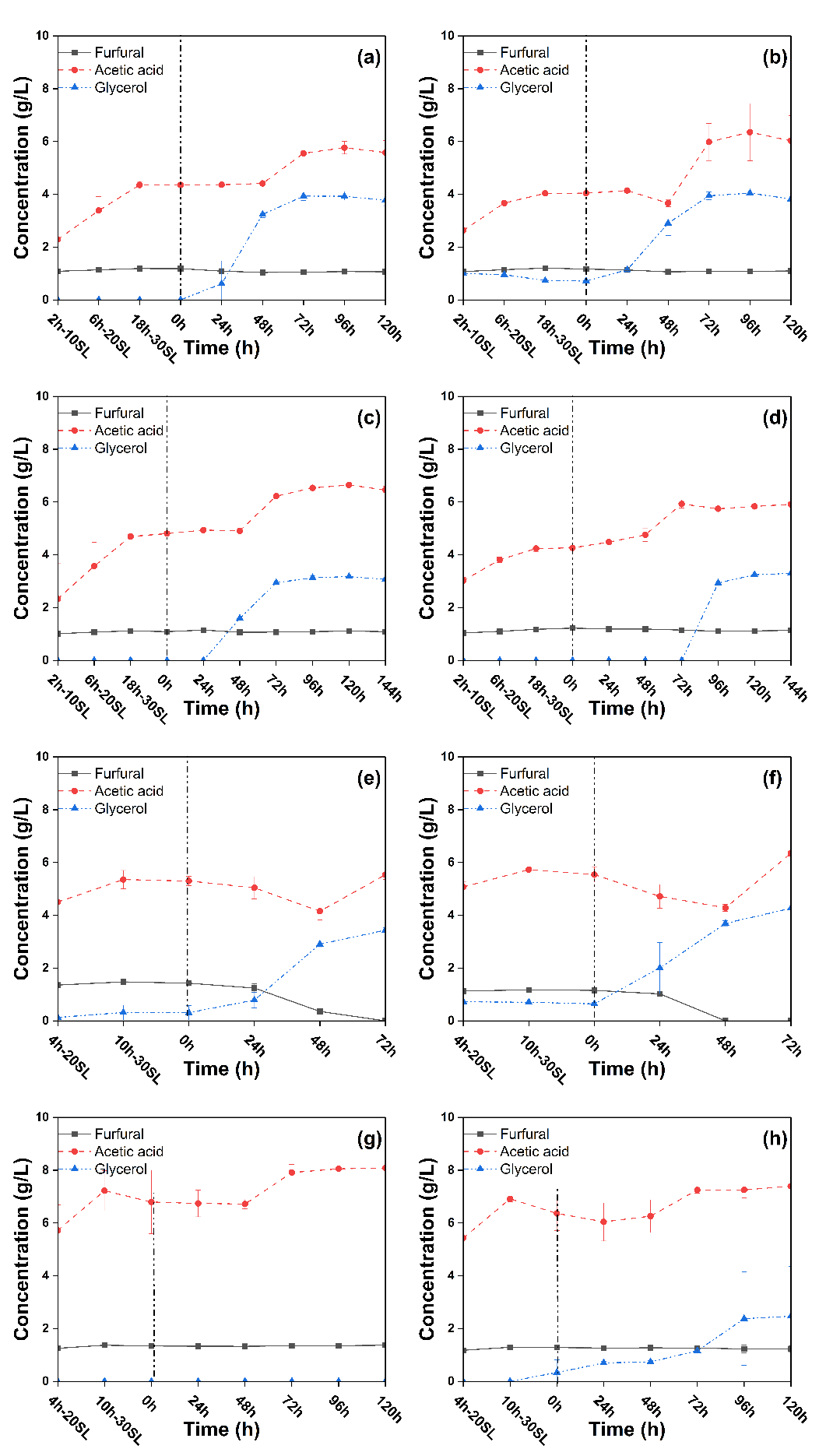

**Fig. S5** Furfural, acetic acid, and glycerol kinetics over the course of the semi-integrated bioprocess of selected wild-type and transgenic samples from the TX430 background from Illinois and Nebraska harvests in 2023 and 2024.

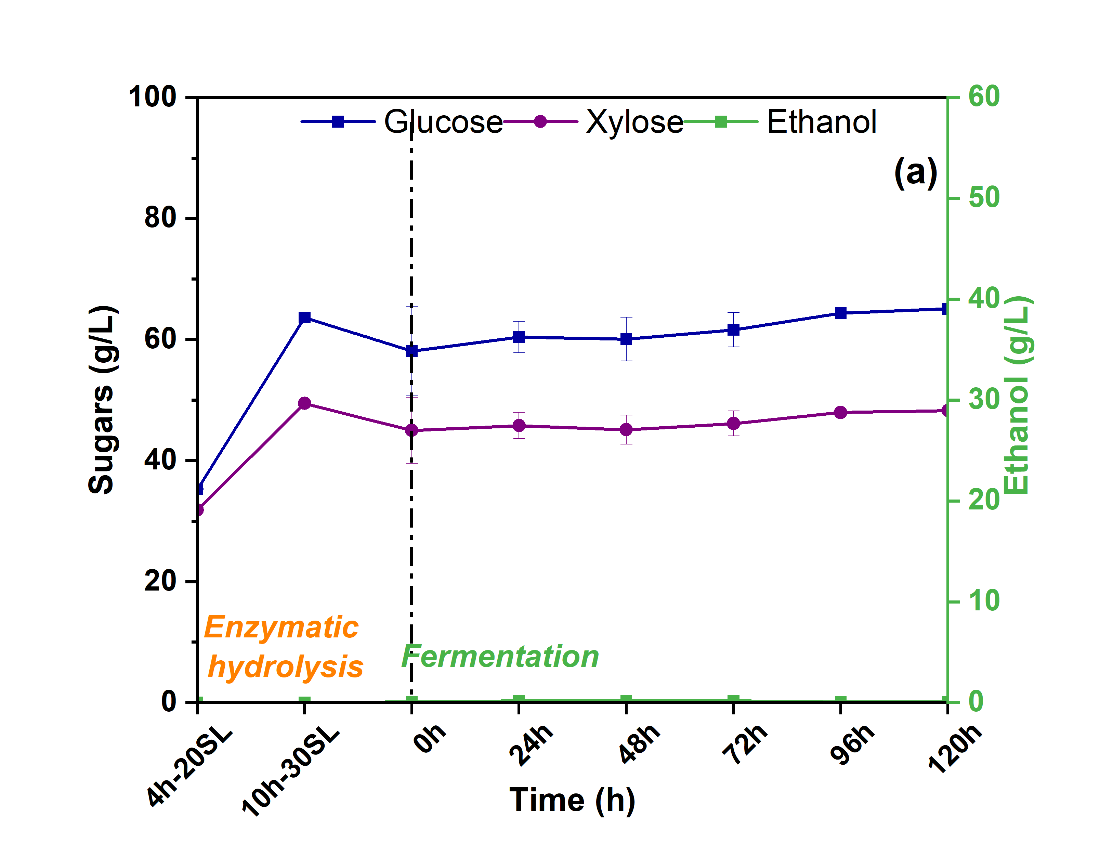

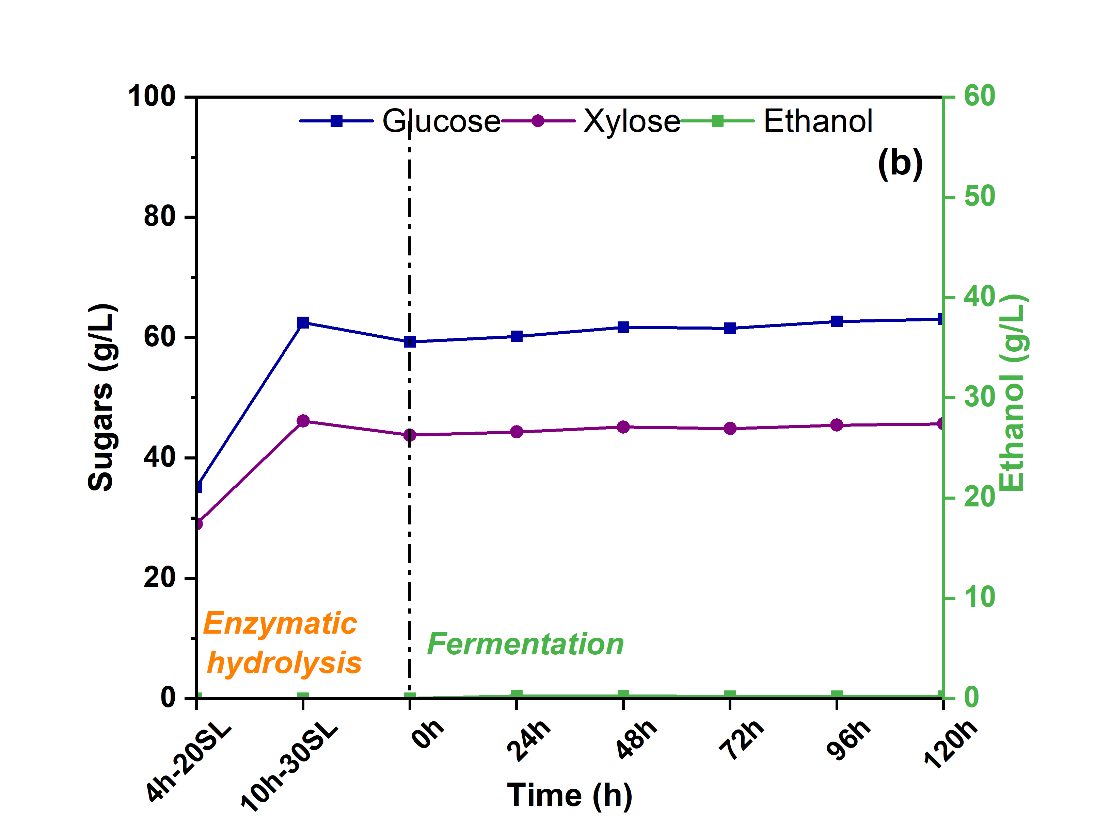

**Fig. S6** Unfermented samples of a) wild-type and b) transgenic sorghum from the TX430 background harvested in 2024, Nebraska.

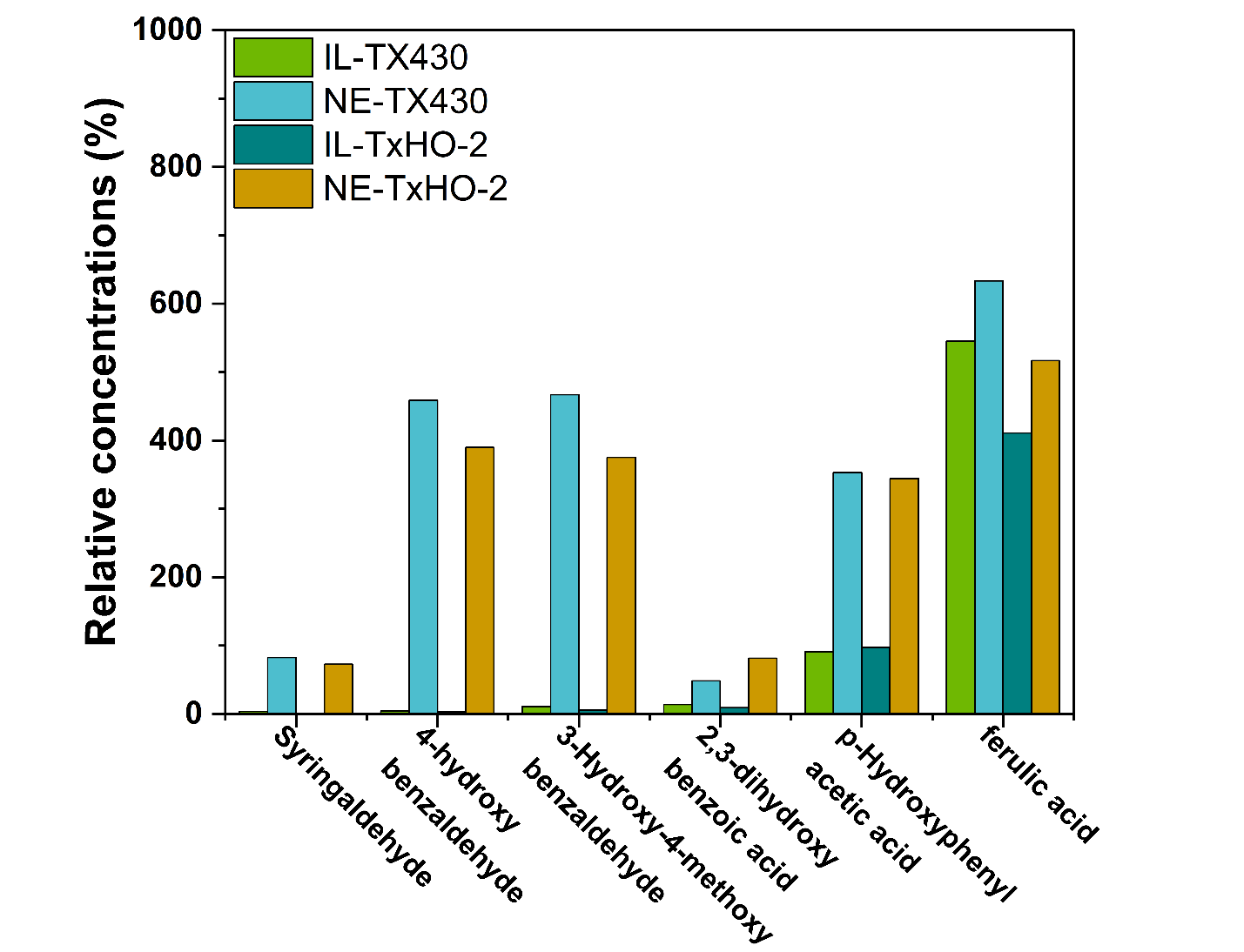

**Fig. S7** Higher phenolic compounds in the 2024 Nebraska harvest of wild-type and transgenic sorghum from the TX430 background, compared with Illinois samples.
